# Mutational profiling of SLC39A14 reveals principles of restorative transporter pharmacology

**DOI:** 10.64898/2026.12.13.773239

**Authors:** Andrè Ferdigg, Gabriel Onea, Ann-Katrin Hopp, Wen-An Wang, Fabian Frommelt, Michael Schoeber, Philipp Leippe, Evandro Ferrada, Giulio Superti-Furga

**Affiliations:** CeMM Research Center for Molecular Medicine of the Austrian Academy of Sciences, Vienna, Austria; Department of Pediatrics and Adolescent Medicine, Medical University of Vienna, Vienna, Austria; The Comprehensive Center for Rare and Undiagnosed Diseases, Medical University of Vienna, Vienna, Austria; Carl and Gerty Cori Institute for Molecular and Computational Metabolism of the Austrian Academy of Sciences, Graz, Austria; Center for Physiology and Pharmacology, Medical University of Vienna, Vienna, Austria; Instituto de Neurociencia, Centro Interdisciplinario de Neurociencia, Universidad de Valparaíso, Valparaíso, Chile; Instituto de Sistemas Complejos de Valparaíso (ISCV), Valparaíso, Chile

## Abstract

Solute carrier (SLC) transporters are frequently implicated in genetic disorders, predominantly through loss-of-function variants. Yet, while the principles of pharmacological inhibition are increasingly understood, a conceptual framework for the rational drug development to restore transporter function is largely missing. Establishing these determinants could enable a transition from variant-specific therapeutic development to mechanism-directed restorative pharmacology. Using the human manganese transporter SLC39A14 as a paradigm, we combined comprehensive deep mutational scanning with structural, biochemical and cellular analyses to dissect the molecular basis of transporter dysfunction. Our variant-effect map recapitulates clinical pathogenicity and reveals distinct loss-of-function mechanisms. Unexpectedly, the extracellular N-terminal domain, a hotspot for pathogenic mutations, is highly sensitive to genetic variation despite being dispensable for transport. Mutations in this domain disrupt disulfide bond formation, exposing unpaired cysteines and engaging endoplasmic reticulum quality-control machinery. Genetically bypassing this folding checkpoint restores plasma membrane localisation and transport activity, demonstrating that pathogenic variants retain intrinsic function. Remarkably, lowering culture temperature partially rescues trafficking of pathogenic variants, while treatment with a small-molecule ligand restores their plasma membrane localisation. Our findings illustrate how systematic mutational profiling can uncover shared, pharmacologically addressable mechanisms of pathogenicity and provide a framework for rationalising the restorative pharmacology of genetically impaired transporters.

## Introduction

Rare genetic diseases collectively affect hundreds of millions of people worldwide. Solute carrier (SLC) transporters represent a prominent class of disease-associated proteins, reflecting their essential roles in cellular and organismal homeostasis^1^. For many SLC-associated disorders, loss of function constitutes the predominant mechanism of pathogenicity, presenting a major challenge for conventional pharmacological intervention^2^. However, loss of function at the cellular level does not necessarily imply an irreversible loss of intrinsic molecular function^3^. Mutations may compromise protein stability, folding, assembly, trafficking or conformational dynamics without fundamentally abolishing transport capacity^4–7^. Distinguishing such potentially reversible defects from those that directly compromise the transport capability could provide a rational basis for prioritising therapeutic opportunities.

The considerable allelic heterogeneity of genetic disorders further challenges drug discovery^4^. Rather than developing therapeutic strategies for individual pathogenic variants, an attractive alternative would be to identify classes of variants that share molecular mechanisms of dysfunction and, consequently, pharmacological vulnerabilities^8^. Systematic mutational profiling, combined with mechanistic characterisation, offers an opportunity to establish the molecular determinants of pharmacological rescuability and thereby rationalise the development of restorative pharmacology^3,9^.

Manganese (Mn) homeostasis provides a compelling paradigm for exploring this concept. As essential trace element, Mn acts as a cofactor for enzymes involved in fundamental physiological processes, including neurotransmitter synthesis, tumour and antiviral immunity, and lipoprotein secretion^10–12^. Systemic Mn levels are tightly regulated by members of the SLC superfamily, including SLC39A8 (ZIP8), SLC39A11 (ZIP11), SLC39A14 ZIP14) and SLC30A10 (ZnT10)^10,13–17^. In the liver, excess circulating Mn is imported into hepatocytes by basolateral SLC39A14 and subsequently secreted into bile via apical SLC30A10, constituting the primary route of systemic Mn clearance^17^.

Loss-of-function (LOF) mutations in SLC39A14 disrupt this clearance mechanism, causing elevated systemic Mn levels with consequent deposition in the basal ganglia region of the brain, resulting in a neurotoxic pathology termed manganism^18^. Individuals with homozygous SLC39A14 LOF mutations develop Hypermanganesemia with Dystonia Type 2 (HMNDYT2), characterized by childhood-onset, rapidly progressive dystonia-parkinsonism and neurodegeneration. Current treatment is limited to reducing systemic Mn by non-specific chelation therapy, but this treatment has minimal efficacy in reversing neurological symptoms and does not address the underlying transport defect and corresponding intracellular Mn deficiency^19^. Restoring transporter function would therefore constitute a mechanism-based therapeutic strategy.

SLC39A14 is a divalent metal transporter of the LIV-1 subfamily of SLC39 (ZIP) transporters, predominantly expressed in the liver, small intestine and pancreas^18,20^. In addition to manganese, it mediates cellular uptake of iron, zinc, and cadmium^21,22^. Its canonical 492-amino-acid isoform is predicted to form a homodimer and comprises an extracellular N-terminal domain, eight transmembrane helices harbouring conserved metal-binding motifs, and a long intracellular loop^20,23–26^. Despite its physiological and clinical relevance, the functional consequences of genetic variation across SLC39A14 remain largely unexplored, with over 800 single-nucleotide variants reported in the general population, the vast majority of unknown clinical significance^27^. As genome sequencing becomes increasingly routine, more variants will be identified, further outpacing our capacity to functionally characterize them and widening this gap.

Here, we performed, to our knowledge, the first comprehensive mutational study of a human metal transporter. By integrating whole-protein deep mutational scanning with structural modelling, subcellular localisation, biochemical analyses and interaction proteomics, we dissected distinct molecular mechanisms of SLC39A14 dysfunction. Beyond enabling clinical variant interpretation, we identified a shared mechanism of pathogenicity affecting multiple disease-associated variants, whereby disruption of disulfide bond formation engages endoplasmic reticulum quality-control machinery despite preserved intrinsic transport competence. Genetic, physical and pharmacological perturbations demonstrate the reversibility of this molecular defect. Our findings illustrate how systematic interrogation of mutational landscapes can reveal therapeutically actionable mechanisms of pathogenicity and provide a framework for rationalising the restorative pharmacology of disease-associated SLC transporters.

## Results

### Establishing a functional profiling platform reveals distinct cellular phenotypes of pathogenic transporter variants

To systematically investigate the functional consequences of genetic variation in SLC39A14, we established a scalable, cell viability-based assay for manganese transport. Previous studies have shown that elevated intracellular manganese levels induce cell death and that the expression of metal transporters modulates cellular sensitivity to manganese^28,29^. Exploiting this relationship, we expressed wild-type and variant SLC39A14 in HEK293T cells under a doxycycline-inducible promoter and assessed cellular sensitivity to manganese.

To benchmark the assay and explore the molecular consequences of pathogenic variation, we selected variants representing distinct structural regions of SLC39A14. Mapping missense mutations in symptomatic patients onto the AlphaFold3-predicted structure revealed two major clusters, one within the transmembrane domain (TMD) and the other within the extracellular N-terminal domain (NTD; Fig. 1a). Within the TMD, pathogenic mutations affect both pore-lining residues, potentially interfering directly with substrate transport, and residues elsewhere in the TMD that may contribute to structural integrity. We selected three well-characterised pathogenic variants: Phe98Val in the NTD, and Gly383Arg and Asn469Lys in the TMD, affecting pore-lining and surface-exposed residues, respectively^18^. As a benign reference, we included Leu33Pro, the most common benign variant in the gnomAD database (allele frequency = 0.495)^27^. We additionally included Glu376His, located within the metal-binding motif, for which the corresponding substitution in the homologous transporter SLC39A8 has been reported to partially impair manganese transport^30^.

**Figure 1.**
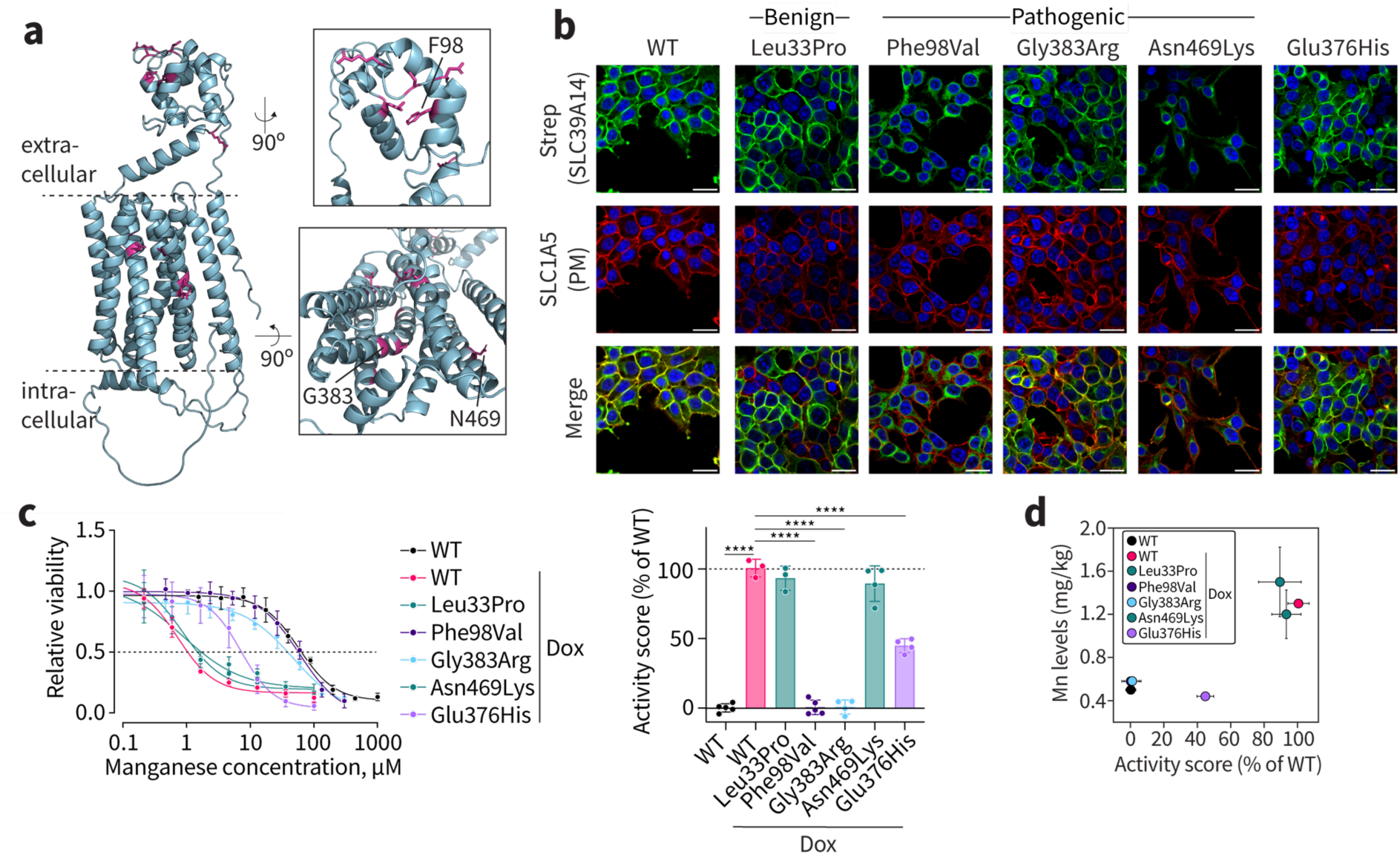
Establishing a functional profiling platform reveals distinct cellular phenotypes of pathogenic transporter variants. **a** AlphaFold3-predicted structure of human SLC39A14, with residues harbouring patient-reported variants highlighted in purple. **b** Representative immunofluorescence images of HEK293T cells over-expressing exogenous wild-type (WT) or variant SLC39A14-Strep-HA (green). SLC1A5 was used as the plasma membrane marker (red) and nuclei are stained with DAPI (blue). **c** Left: manganese dose–response viability curves for HEK293T cells over-expressing exogenous WT or variant SLC39A14-Strep-HA. Data show mean ± SD from at least three independent replicates. Right: bar graph shows the corresponding activity scores of WT and variant SLC39A14 as percentage of WT activity, calculated from the LC_50_ values derived from the viability curves. Statistical significance was determined by one-way ANOVA with Dunnett’s correction (**** *p* < 0.0001). **d** Scatter plot comparing the activity scores shown in (c) with intracellular manganese concentrations in untreated cells, measured by ICP–MS and normalized to cell mass (mg kg⁻¹). Pearson correlation coefficient *R* = 0.87, *p* = 0.012. Data show mean ± SD.

We first investigated whether these variants differed in their ability to reach the plasma membrane (PM), using SLC1A5 and calreticulin as markers of the PM and endoplasmic reticulum (ER), respectively (Fig. 1b and Supplementary Fig. 1a). Wild-type SLC39A14, Leu33Pro and Glu376His readily localised to the PM. In contrast, the pathogenic variants exhibited distinct localisation phenotypes: Gly383Arg reached the PM, whereas Phe98Val and Asn469Lys were predominantly retained in the ER, with a small fraction of Asn469Lys reaching the PM (Supplementary Fig. 1b). Thus, pathogenic variation can differentially affect the cellular trafficking of SLC39A14.

We next assessed transporter function by measuring cell viability following manganese exposure. Expression of wild-type SLC39A14 increased cellular sensitivity to manganese approximately 100-fold relative to uninduced cells (LC_50_ = 0.63 ± 0.19 µM vs. 56.6 ± 7.7 µM), consistent with enhanced manganese uptake (Fig. 1c, left panel). To compare transporter function across variants, we derived an activity score from the dose–response curves relative to wild-type SLC39A14 (*Methods;* Fig. 1c, right panel). The benign variant Leu33Pro retained full activity, whereas the pathogenic variants Gly383Arg and Phe98Val were functionally inactive in this assay, despite their markedly different subcellular localisation. Glu376His exhibited intermediate activity, consistent with the involvement of this residue in manganese coordination. Notably, Asn469Lys retained near-wild-type activity despite its pronounced trafficking defect, in agreement with previous observations^18^. To independently validate the assay, we quantified intracellular manganese accumulation under basal culture conditions by inductively coupled plasma mass spectrometry (ICP-MS). Cellular manganese levels correlated significantly with the activity scores derived from manganese-induced toxicity (Fig. 1d, Pearson *R =* 0.87, *p* = 0.012). Together, these results establish a scalable platform for systematic functional profiling of SLC39A14 variants and highlight that similar loss-of-function phenotypes can be associated with distinct defects in transporter localisation and activity. This distinction prompted us to investigate the molecular determinants of transporter dysfunction across the entire mutational landscape of SLC39A14.

### Systematic mutational profiling reveals structural and biophysical determinants of transporter function

To systematically explore the molecular determinants of SLC39A14 function, we performed a whole-protein deep mutational scan (DMS) across 491 residues, using manganese-induced toxicity as a selection pressure and barcode sequencing as a readout. Using the DIMPLE approach, we generated a mutational library comprising all possible single-amino-acid substitutions, together with one stop-gain and one synonymous mutation per position as controls^31^. Including the wild-type cDNA, the library comprised 10,296 variants, with complete mutational coverage and an even distribution across the protein sequence (Supplementary Fig. 2a, 2b).

Following integration of the library into HEK293T cells, we exposed the cell population to 10 µM manganese, a concentration that selectively compromises the viability of cells expressing functional transporters, thereby enriching for loss-of-function (LOF) variants (Fig. 1c, 2a). We monitored variant frequencies by deep sequencing over 96 hours, achieving 100% coverage of possible missense mutations across SLC39A14, with high reproducibility across biological triplicates (Pearson *R* = 0.87–0.93; Supplementary Fig. 2c, 2d). Regression analysis of variant frequencies yielded a functional score reflecting cellular transport activity, with wild-type activity set to zero and negative scores indicating impaired function. As expected, synonymous variants clustered around zero, whereas stop-gain variants predominantly occupied the extreme negative end of the score distribution (Fig. 2b). Missense variants exhibited a bimodal distribution, consistent with previous DMS studies^32^. Applying a Gaussian mixture model to the functional score distribution, we classified approximately 64% of the missense variants as functional, 20% as intermediate and 16% as non-functional (Supplementary Fig. 2e).

**Figure 2.**
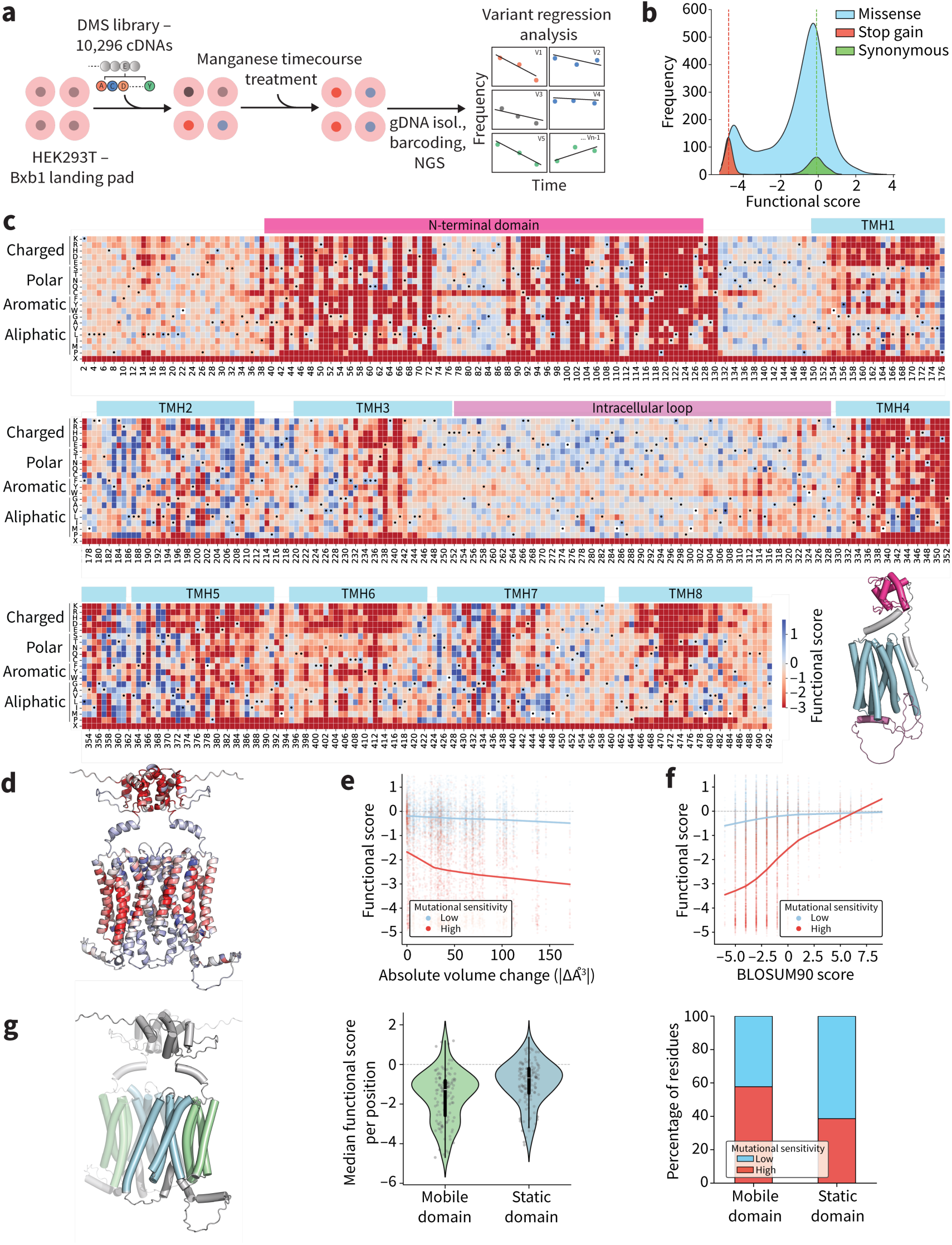
Systematic mutational profiling reveals structural and biophysical determinants of transporter function. **a** Schematic overview of the pooled deep mutational scanning (DMS) workflow, adopted from^43^. **b** Distribution of DMS-derived functional scores for all variants, normalized to the wild-type score (set to 0). **c** Heatmap of functional scores relative to WT for all amino acid substitutions, with variant amino acids on the y axis and protein positions on the x axis. Reduced and increased activity are shown in red and blue, respectively, with dots indicating the WT sequence. Secondary-structure elements are shown above and coloured as in the adjacent AlphaFold3-predicted structure. **d** AlphaFold3-predicted human SLC39A14 homodimer, coloured by mean functional score at each position. **e** Functional score versus absolute change in van der Waals volume relative to WT. Variants are stratified by site sensitivity, with sensitive sites defined by a median functional score below −1.1 (2×SD of synonymous variants). Lines show LOESS fits for each group. **f** Functional score per variant versus BLOSUM90 score, stratified by site sensitivity as defined in (e). **g** Left: AlphaFold3-predicted human SLC39A14 homodimer, with static and mobile transmembrane domains shown in blue and green, respectively. Middle: violin plots show the distribution of median positional functional scores for missense mutations within each domain; points represent individual positions, and box plots indicate the median and interquartile range. Median scores were −0.630 for the static domain (*n* = 127) and −1.158 for the mobile domain (*n* = 116; two-sided Mann–Whitney *U* test, *p* = 9.84 × 10⁻⁶). Right: bar graph shows the proportion of high- and low-sensitivity positions in each domain. High-sensitivity positions comprised 57.8% of the mobile domain (67/116) and 38.6% of the static domain (49/127; Fisher’s exact test, odds ratio = 2.18, *p* = 3.17 × 10⁻³).

To relate mutational tolerance to protein architecture, we mapped functional scores onto the secondary and predicted tertiary structures of SLC39A14. The extracellular N-terminal domain (NTD) and the transmembrane domain (TMD) emerged as the principal regions of mutational intolerance, whereas the NTD loop (residue 73–90), the helix connecting the NTD and TMD (residue 130–150), and the disordered intracellular loop (residue 253–330) were considerably more permissive to amino-acid substitutions (Fig. 2c). Notably, the introduction of cysteines throughout the extracellular NTD was particularly detrimental, suggesting a specific biochemical constraint within this domain. Mapping positional functional scores onto the AlphaFold3-predicted homodimeric structure of SLC39A14 revealed a strong relationship between mutational intolerance and structural organisation (Fig. 2d). Buried residues were significantly less tolerant of substitutions than solvent-exposed residues (median functional scores: – 1.186 versus –0.424; *p* = 1.99 × 10^−14^; Supplementary Fig. 2g). FoldX-based estimates of changes in thermodynamic stability^33^ showed a modest but highly significant correlation between predicted destabilisation and loss of function (Spearman *ρ* = −0.245, *p* = 7.50 × 10⁻¹⁰⁸; Supplementary Fig. 2h), consistent with protein destabilisation contributing to transporter dysfunction^34^. At mutation-sensitive positions, greater functional impairment was associated with larger changes in amino-acid volume and greater physicochemical dissimilarity, as assessed using the BLOSUM90 matrix^35^ (Fig. 2e, 2f). To identify more specific physicochemical constraints, we grouped amino acids according to their chemical properties (aromatic, aliphatic, charged, polar, cysteine). Substitutions across chemical classes were generally detrimental, particularly at aliphatic, polar and aromatic residues (Supplementary Fig. 2f). Charged residues tolerated charge reversals more readily than aromatic substitutions, whereas cysteines exhibited pronounced mutational intolerance irrespective of the chemical identity of the substituting residue. Together, these observations implicate protein stability, hydrophobic and aromatic packing, and cysteine-dependent structural constraints as major determinants of cellular transporter function.

We next asked whether the mutational landscape also captured constraints imposed by the molecular mechanism of substrate transport. SLC39 family members operate through an elevator-type mechanism, whereby a mobile substrate-binding domain moves relative to a static scaffold domain^36^. Both conserved metal-binding motifs (DGxHNFxDG in TMH4 and EExPHExGD in TMH5) reside within this mobile domain. Consistent with its direct involvement in substrate binding and translocation, the mobile domain (TMH1, 4, 5, 6) exhibited significantly greater mutational intolerance than the static domain (TMH2, 3, 7, 8), both in terms of functional scores (–1.268 versus –0.679; Mann–Whitney *U* = 9806, *p* = 8.3 × 10^−6^) and the proportion of mutation-sensitive positions (58% versus 39%; Fig. 2g).

Collectively, the mutational landscape of SLC39A14 captures both general biophysical constraints associated with protein architecture and specific constraints imposed by the molecular transport mechanism. Intriguingly, the pronounced mutational intolerance of the extracellular N-terminal domain, particularly its sensitivity to the introduction of cysteines, points to additional molecular determinants of transporter function beyond those directly associated with substrate binding and translocation.

### The transporter mutational landscape captures clinical pathogenicity

A major motivation for systematic mutational profiling is its potential to inform the clinical interpretation of genetic variation, particularly given the large proportion of variants of uncertain significance (VUS)^37,38^. To determine whether our experimentally derived functional landscape captures population-level genetic constraint and clinical pathogenicity, we examined SLC39A14 variants reported in gnomAD and ClinVar. Combining both datasets, we identified 815 single-nucleotide variants (missense, synonymous, and stop-gain), corresponding to 748 distinct protein-level variants, of which 745 had an associated DMS functional score (*Methods*). Greater deviation from the wild-type functional score was associated with lower population allele frequencies (Spearman *ρ* = –0.132, *p* = 4.02 × 10^−4^; Fig. 3a), consistent with purifying selection against functionally detrimental variants^27^. Comparison with ClinVar annotations revealed that benign and likely benign variants clustered around the wild-type score and were uniformly classified as functional, whereas eight of ten pathogenic or likely pathogenic variants were classified as intermediate or non-functional (Fig. 3b). Among the 657 variants lacking a clinical classification or classified as VUS, 114 exhibited reduced or abolished cellular transporter function, providing experimental evidence to inform their clinical interpretation.

**Figure 3.**
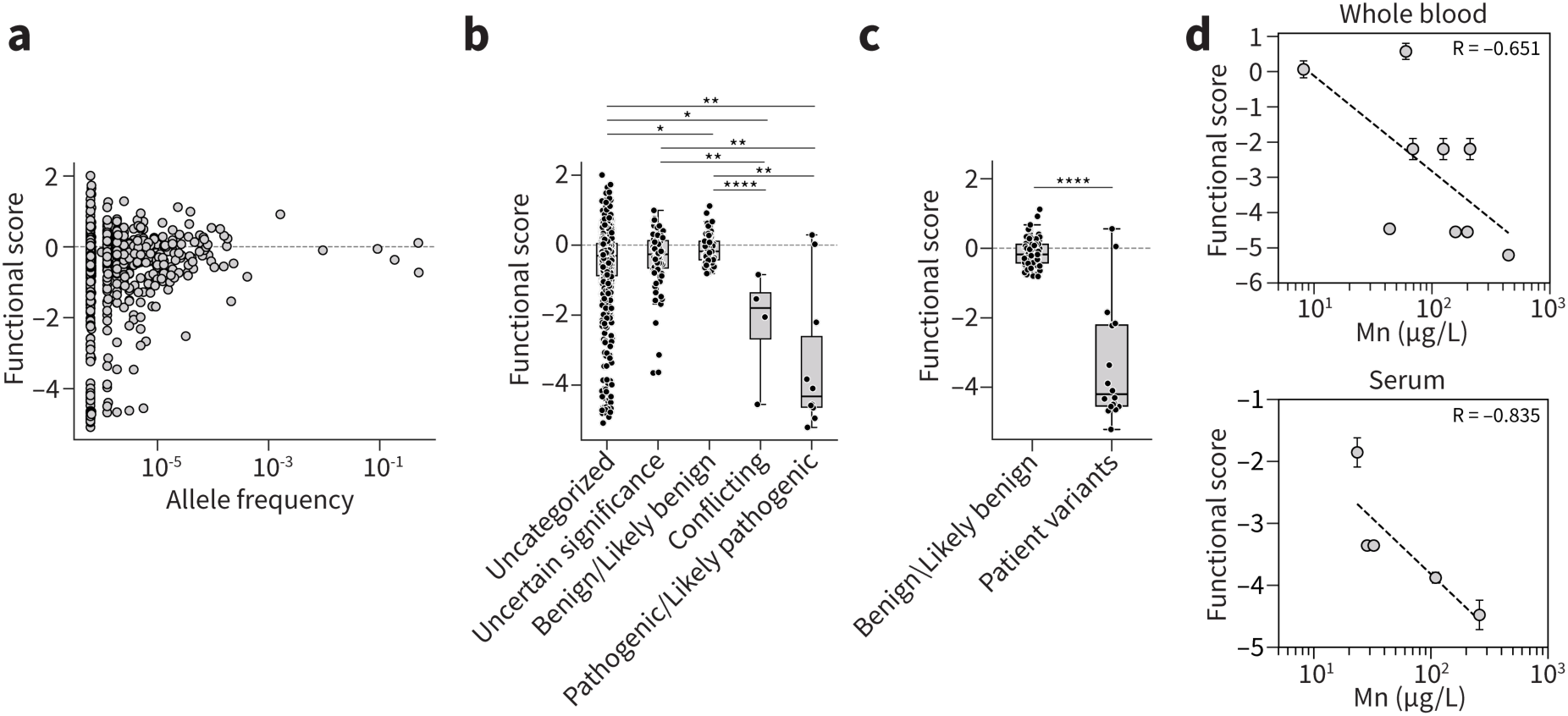
The transporter mutational landscape captures clinical pathogenicity. **a** Relationship between DMS-derived functional score and gnomAD allele frequency. Because both reduced- and increased-function variants may be deleterious, the absolute deviation of the functional score from zero was used for correlation analysis. Functional deviation was negatively correlated with allele frequency (Spearman’s *ρ* = – 0.132, *n*=718, two-sided *p* = 4.02 × 10^−4^). **b** DMS-derived functional scores for variants in ClinVar and gnomAD, grouped by ClinVar clinical-significance category. Each point represents one protein-level variant; boxes show the median and interquartile range. Variants without a usable ClinVar assertion, including gnomAD-only variants, were classified as *uncategorised*. Category sizes were: uncategorised, 574; uncertain significance, 83; benign/likely benign, 73; conflicting, 4; and pathogenic/likely pathogenic, 10. Brackets and asterisks indicate significant pairwise differences after Holm correction of two-sided Mann–Whitney tests (* *p* < 0.05, ** *p* < 0.01, **** *p* < 0.0001); nonsignificant comparisons are not shown. **c** Comparison of functional score for benign/likely benign ClinVar variants from (b) and literature-reported SLC39A14 variants reported in symptomatic patients. Each point represents one protein-level variant. Groups were compared using a two-sided Mann–Whitney U test (*U* = 1195, *p* = 8.54 × 10^−8^). **d** Relationship between literature-reported serum and whole blood manganese concentrations of patients harbouring SLC39A14 pathogenic variants and DMS-derived functional scores of the same variants derived from this study. Error bars indicate the standard error of the functional score. Pearson correlations and linear regressions were calculated using - transformed manganese concentrations. Measurements identified as outliers by both the | z | > 3 and 1.5×IQR criteria were excluded.

To further assess the clinical relevance of our functional landscape, we examined the 18 SLC39A14 variants reported in symptomatic patients. Only 11 of these were represented in ClinVar or gnomAD, of which just four were annotated as pathogenic. Patient-associated variants exhibited significantly lower functional scores than benign or likely benign variants (Mann–Whitney U test *U* = 1,195, *p* = 8.55 × 10^−8^), with 16 of 18 classified as intermediate or non-functional (Fig. 3c). Notably, five patient-associated variants fell within the intermediate functional category, suggesting that partial impairment of cellular transporter function can be sufficient to contribute to disease. These included Asn469Lys, which retained substantial transport activity in our individual characterisation (Fig. 1) and in previous studies^18^. Patient-associated variants also showed a tendency towards enrichment at buried residues and among substitutions predicted to destabilise the protein, although neither association reached statistical significance (Supplementary Fig. 3a, 3b).

We next examined whether experimentally determined transporter function was associated with the biochemical manifestation of disease. Among 12 patients with available manganese measurements, functional scores correlated inversely with manganese concentrations in both whole blood (Pearson *R* = −0.651, one-tailed *p* = 0.029) and serum (Pearson *R* = −0.835, one-tailed *p* = 0.039; Fig. 3d), consistent with impaired SLC39A14 function compromising systemic manganese clearance^18^. Thus, despite the simplified cellular context of our assay, the experimentally derived mutational landscape captures clinically relevant aspects of SLC39A14 dysfunction.

We finally asked whether experimental functional profiling provides information beyond that captured by computational predictors of variant pathogenicity. Comparison of our functional scores with AlphaMissense predictions^39^ revealed a moderate overall correlation (Spearman *ρ* = −0.393; Supplementary Fig. 3c), comparable to previous studies^38^. Of the 15 patient-associated missense variants, eight were identified as detrimental by both approaches. Remarkably, five patient-associated variants classified as functionally impaired by DMS but not predicted to be pathogenic by AlphaMissense (functional score < −1.1, AlphaMissense score < 0.564) were all located within the extracellular NTD (Leu59Gln, Asn102Asp, Ser104Ile, Arg108Trp, Arg128Trp). More generally, NTD variants were enriched among substitutions whose detrimental effects were captured by DMS but not by AlphaMissense (Supplementary Fig. 3d). This discrepancy may partly reflect the lower evolutionary conservation of the NTD relative to the TMD, as determined across 155 orthologues (Mann-Whitney, Bonferroni-corrected *U* = 19,059, *p* = 6.97×10⁻²⁴; Supplementary Fig. 3e). Conversely, AlphaMissense identified two patient-associated TMD variants (Gly356Ser and Pro379Leu) whose functional impairment was not captured by our DMS assay, illustrating the complementary nature of the two approaches. The striking clustering of experimentally identified detrimental variants overlooked by AlphaMissense within the extracellular NTD prompted us to investigate whether variants in different regions of SLC39A14 impair transporter function through distinct mechanisms that are not readily inferred from evolutionary conservation or structural context alone.

### Loss-of-function variants segregate into distinct mechanistic classes

Although systematic mutational profiling reveals the functional consequences of genetic variation, it does not necessarily resolve the underlying molecular defects. Loss of cellular transporter function may arise from impaired substrate binding or translocation, reduced protein abundance, defective assembly or aberrant intracellular trafficking^40^. Distinguishing between these mechanisms is particularly relevant to the development of strategies for restoring transporter function. We therefore individually characterised 17 SLC39A14 variants spanning the full range of DMS functional scores and distributed across the protein structure. These included understudied patient-associated variants (Asn102Asp, Leu353Arg. Gly366Ser, Tyr438Cys) and variants with high population allele frequencies (Pro8Arg, Thr90Met, Leu170Val).

All variants were detectable upon expression in HEK293T cells, although their protein abundance varied considerably (Fig. 4a and Supplementary Fig. 4a). Several TMD variants (Tyr183Asp, Leu353Arg, Gly366Ser) exhibited markedly reduced abundance, consistent with their predicted destabilisation. Beyond compromising protein abundance, structural defects may interfere with protein maturation and trafficking through the secretory pathway, processes tightly regulated by ER quality-control mechanisms^41,42^. To systematically compare subcellular localisation independently of differences in protein abundance, we quantified the colocalisation of each variant with the PM marker SLC1A5 and the ER marker calreticulin. Of the 22 variants characterised, including those analysed in Fig. 1, 14 localised predominantly to the PM, four exhibited dual PM and ER localisation, and four were fully retained in the ER (Fig. 4b). Variants classified as functional by DMS localised exclusively to the PM, whereas all variants exhibiting trafficking defects showed reduced functional scores (Supplementary Fig. 4b). High-frequency population variants (Pro8Arg, Leu33Pro, Thr90Met, and Leu170Val) retained both PM-localisation and function. Conversely, five of the seven patient-associated variants exhibited impaired PM localisation. Notably, seven of the 14 PM-localised variants nevertheless exhibited reduced function, demonstrating that successful trafficking to the PM does not necessarily confer transport competence. Thus, impaired protein abundance, defective trafficking and functional impairment despite correct localisation emerge as distinct, potentially overlapping molecular manifestations of transporter dysfunction.

**Figure 4.**
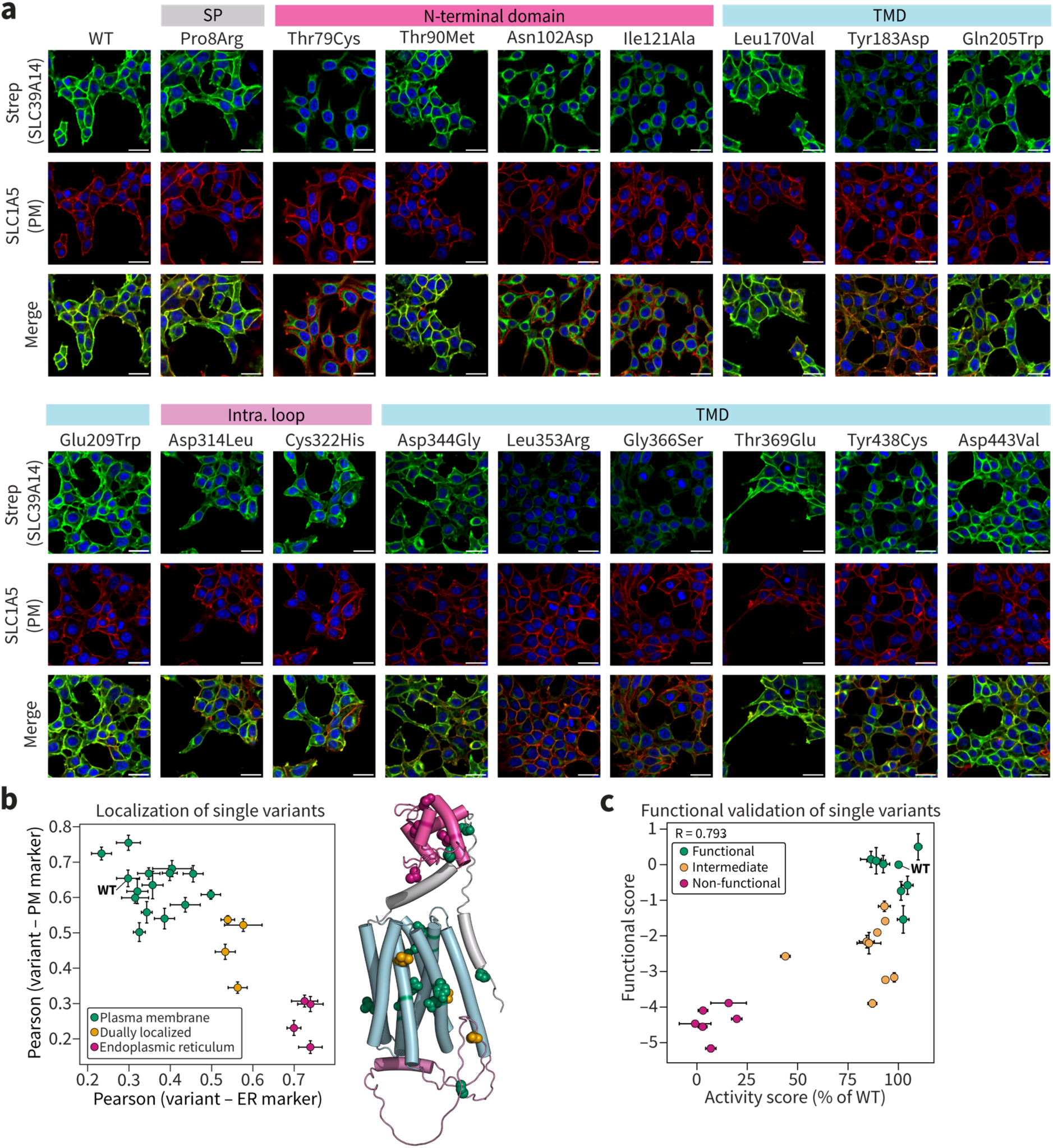
Loss-of-function variants segregate into distinct mechanistic classes. **a** Representative immunofluorescence images of HEK293T cells over-expressing exogenous wild-type (WT) or variant SLC39A14-Strep-HA (green). SLC1A5 was used as the plasma membrane (PM) marker (red) and nuclei are stained with DAPI (blue). Secondary-structure elements are indicated above the images and coloured according to the structure shown in (b). TMD, transmembrane domain; SP, signal peptide; Scale bar, 25 µm. **b** Scatter plot of Pearson correlation coefficients between the SLC39A14–Strep signal and either the plasma-membrane marker (y-axis) or an endoplasmic-reticulum marker (x-axis). Individual variants are color-coded by assigned subcellular-localization category. Data show mean ± SEM. Variant positions are mapped onto the AlphaFold3-predicted SLC39A14 structure. **c** Comparison of DMS-derived functional scores and viability assay-derived activity scores, including variants from Figure 1b. Vertical error bars indicate mean ± SEM for DMS functional scores; horizontal error bars indicate mean ± SEM from at least three biological replicates for activity scores. Variants are color-coded by Gaussian mixture model-assigned functional category. Pearson correlation, *R* = 0.793.

We next examined whether these phenotypes were associated with specific structural regions of SLC39A14. Within the TMD, detrimental substitutions exhibited heterogeneous localisation phenotypes. Pore-proximal substitutions (Gly383Arg, Glu376His, Glu209Trp, Gln205Trp, Asp344Gly) largely retained PM localisation (Supplementary Fig. 4c). In contrast variants located elsewhere in the TMD (Asn469Lys, Gly366Ser, Leu353Arg) exhibited impaired PM localisation and reduced protein abundance (Fig. 4a; Supplementary Fig. 4a, 4c). The patient-associated variant Tyr438Cys mapped to the predicted dimerisation interface, prompting us to examine whether constraints associated with homodimerisation were reflected in our mutational landscape. By comparing predicted stability scores for the dimeric and monomeric states, as previously described^43^, we identified 32 residues potentially important for homodimerisation, including Tyr438 (Supplementary Fig. 4d). Substitutions at these positions exhibited significantly lower functional scores than those at other positions (median: –2.1 versus –0.65; *p* = 6.83 × 10^−15^), supporting a contribution of dimerisation to transporter function^44^.

Beyond the TMD, two detrimental variants within the intracellular loop (Asp314Leu and Cys322His) exhibited increased ER localisation while retaining substantial PM localisation, suggesting a potential contribution of this region to transporter trafficking^45^ (Supplementary Fig. 4c). Strikingly, the detrimental NTD variants examined were consistently associated with complete ER retention. These included Thr79Cys, a substitution introducing a cysteine at a solvent-exposed position within an otherwise mutation-tolerant loop. This observation was particularly intriguing in light of the pronounced intolerance of the NTD to cysteine substitutions revealed by our DMS (Fig. 2c).

To further resolve the functional consequences of these molecular defects, we determined manganese dose–response relationships for each variant across a broader concentration range than that employed in the pooled screen (Supplementary Fig. 4e). This allowed us to discriminate fully transport-dead variants from those with only partially reduced activity. The resulting activity scores correlated well with the DMS-derived functional scores (Pearson coefficient *R* = 0.793; Fig. 4c). Most variants classified as intermediate by the DMS screen reached near-WT activity (80–95% of WT) in the dose-response assay, indicating that their reduced performance in the single-concentration screen reflects a partial, concentration-dependent transport deficiency rather than a complete loss of function. By contrast, variants classified as non-functional remained severely impaired, with activity scores below 25% of wild-type. Together, these analyses reveal that similar degrees of cellular transporter dysfunction can originate from distinct molecular defects, involving protein abundance, intracellular trafficking, assembly or the transport machinery itself. Whereas detrimental TMD variants exhibited considerable mechanistic heterogeneity, the consistent ER retention of detrimental NTD variants pointed towards a shared molecular mechanism of pathogenicity. We therefore investigated the structural and biochemical basis of this domain-specific vulnerability.

### A folding checkpoint uncouples cellular transporter activity from intrinsic transport competence

Comparison of highly mutation-sensitive positions across SLC39A14 revealed that substitutions at such positions within the NTD were almost uniformly detrimental (Supplementary Fig. 5a). Remarkably, however, deletion of the entire NTD (Δ40–130) resulted in a transporter that localised predominantly to the PM, consistent with previous reports for the homologs SLC39A4 and SLC39A8^46,47^, and that retained transport activity (Supplementary Fig. 5b, 5c). This contrast prompted us to ask whether detrimental NTD substitutions cause ER retention by disrupting a specific structural feature within the domain.

Examination of the AlphaFold3-predicted NTD structure revealed three cysteines (Cys91, Cys118, and Cys130), predicted to form an intramolecular disulfide bond (Cys91–Cys130) and an intermolecular disulfide bond (Cys118–Cys118), covalently linking the two monomers (Supplementary Fig. 5d). Consistent with this structural prediction, immunoblotting under non-reducing conditions revealed a higher-molecular-weight species corresponding to the expected size of the covalent dimer (Fig. 5a). This species was absent upon either simultaneous substitution of all three cysteines with alanine or deletion of the entire NTD.

**Figure 5.**
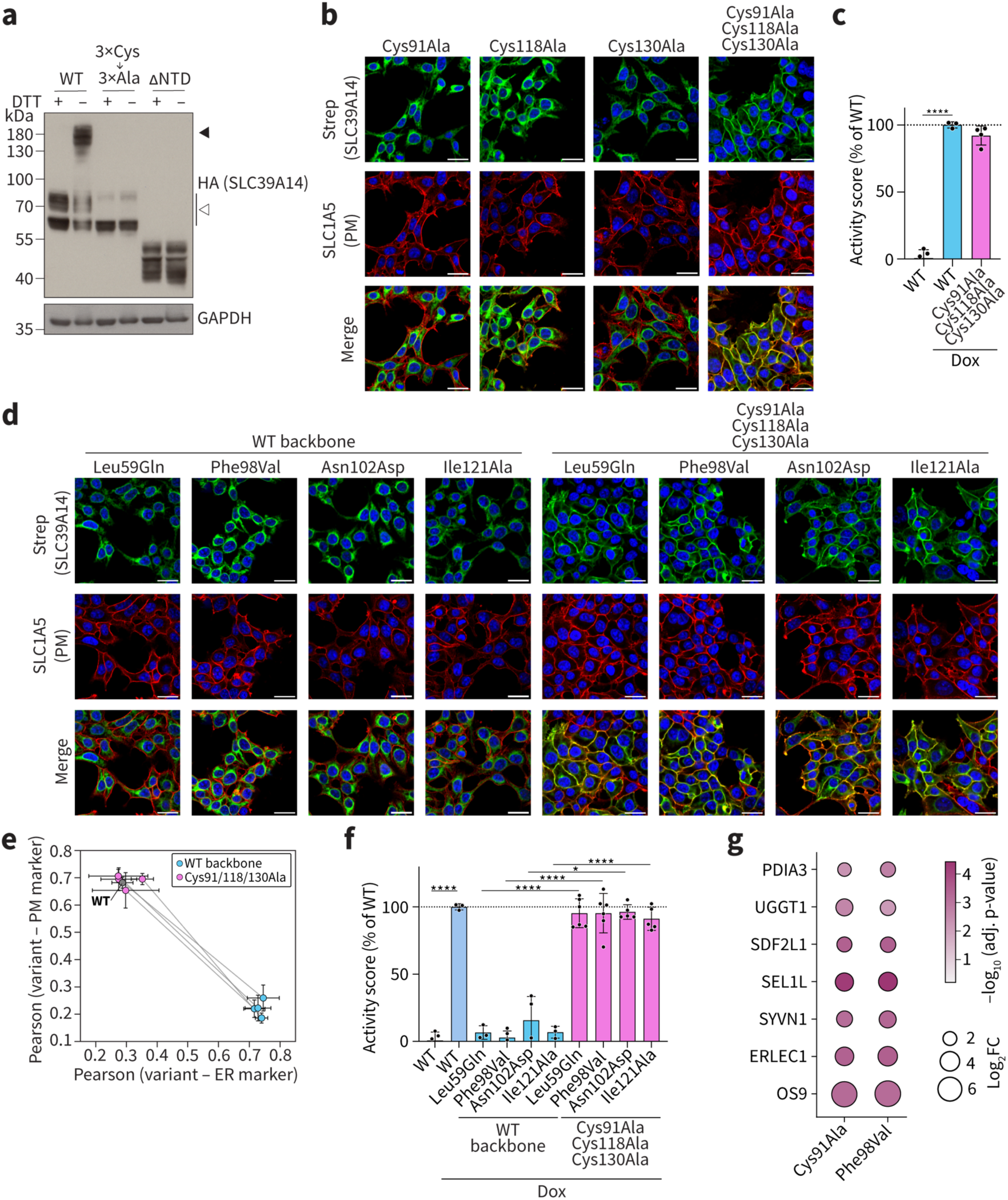
A folding checkpoint uncouples cellular transporter activity from intrinsic transport competence. **a** Western blot analysis of HEK293T cells expressing wild-type (WT) SLC39A14-Strep-HA, an NTD cysteine-deficient construct (3xCys-to-3xAla substitutions: Cys91Ala, Cys118Ala, and Cys130Ala), or an NTD deletion construct (ΔNTD; Δ40–130), in the presence or absence of the reducing agent DTT. SLC39A14 was detected using an anti-HA antibody, and GAPDH served as a loading control. White and black arrowheads indicate monomeric and dimeric SLC39A14, respectively. **b** Representative immunofluorescence images of HEK293T cells expressing SLC39A14-Strep-HA variants (green). The plasma membrane (PM) is labelled with SLC1A5 (red), and nuclei are stained with DAPI (blue). Scale bar, 25 µm. **c** Activity scores relative to WT, calculated from LC_50_ values determined through manganese dose-response curves. Data show mean ± SD from at least three independent replicates. Statistical significance was determined using one-way ANOVA with Dunnett’s correction (**** *p* < 0.0001); only significant differences are indicated. **d** Representative immunofluorescence images of HEK293T cells expressing NTD variants of SLC39A14-Strep-HA (green), either in the wild-type backbone or in an NTD cysteine-deficient backbone (Cys91Ala, Cys118Ala, Cys130Ala). The PM is labelled with SLC1A5 (red), and nuclei are stained with DAPI (blue). Scale bar, 25 µm. **e** Scatterplot of Pearson correlation coefficients between the SLC39A14-Strep signal and either the plasma-membrane marker (y-axis) or an endoplasmic-reticulum marker (x-axis) of NTD-variants in wild-type backbone or NTD-cysteine-deficient backbone from Fig. 5d and Supplementary Fig. 5f. Data are mean ± SD of three independent experiments. Removal of the N-terminal cysteines significantly increased PM localization and decreased ER localization for all four variants (two-sided Welch’s unpaired t-tests, Holm-adjusted *p* < 0.05; *n* = 3 per group). **f** Activity scores as percentage of WT scores for NTD variants of SLC39A14-Strep-HA in either the WT backbone or the NTD-cysteine-deficient backbone (Cys91Ala, Cys118Ala, Cys130Ala), derived from manganese dose-response curves. Data for the WT backbone were taken from Fig. 1c and Supplementary Fig. 3e. Data show mean ± SD from at least three independent replicates. Statistical significance comparing the same variant in the two backbones was determined using one-way ANOVA with Šídák correction (* *p* < 0.05; **** *p* < 0.0001). **g** Bubble plot showing the enrichment of interactors in Cys91Ala and Phe98Val relative to WT from interaction proteomics analysis, restricted to proteins that were significant interactors against the GFP negative control. Shown are the two most inclusive gene ontology (GO) terms ‘De novo’ post-translational protein folding (GO:0051084) and Response to endoplasmic reticulum stress (GO:0034976). Dot size indicates the log_2_ fold change (log_2_FC) relative to WT; dot colour indicates statistical significance (–log_10_ adjusted p-value).

Given that exposed, unpaired cysteines constitute a well-established signal for ER retention^41^, we investigated whether perturbing the cysteine configuration of the NTD affects transporter maturation. Individual substitution of each of the three native cysteines resulted in ER retention (Fig. 5b, Supplementary Fig. 5e). Conversely, our mutational landscape revealed that introducing an additional cysteine at almost any position within the NTD was highly detrimental (Fig. 2c). These observations suggested that both the removal of a native cysteine and the introduction of an additional one may compromise transporter function through perturbation of disulfide bond formation. Strikingly, simultaneous removal of all three NTD cysteines restored both PM localisation and transport activity to levels comparable to wild-type SLC39A14 (Fig. 5b, 5c). Thus, proper transporter maturation appears to depend less on formation of the native disulfide bonds themselves than on avoiding an unpaired cysteine configuration within the NTD.

We next asked whether genetically diverse pathogenic NTD variants converge on this cysteine-dependent mechanism of ER retention. We selected four NTD variants, including three patient-associated variants (Leu59Gln, Phe98Val, Asn102Asp) and an additional experimentally identified detrimental variant. Remarkably, introduction of each of these substitutions into the triple-cysteine-to-alanine background restored PM localisation to levels comparable to wild-type SLC39A14 (Fig. 5d, 5e, Supplementary Fig. 5f). Importantly, the genetically rescued variants also regained near-wild-type activity in the manganese dose–response assay (Fig. 5f). These findings demonstrate that the detrimental effects of structurally distinct NTD mutations can be overcome by a common genetic intervention, revealing that these variants retain the capacity to transport manganese.

To investigate the cellular machinery associated with this folding defect, we performed interaction proteomics on the pathogenic variant Phe98Val and the cysteine-deficient variant Cys91Ala, the latter serving as a reference for disrupted disulfide bond formation. Relative to wild-type SLC39A14, we identified 25 and 22 enriched interactors (log2FC > 2) enriched in the Phe98Val and Cys91Ala interactomes, respectively, with gene ontology analysis revealing a pronounced enrichment of ER-associated terms in both interactomes (Supplementary Fig. 5g). Notably, both variants exhibited increased association with the protein disulfide isomerase A3 (PDIA3/ERp57) and the folding factors UGGT1 and SDF2L1, consistent with engagement of the ER protein-folding machinery^48^ (Fig. 5g). Both interactomes also showed enrichment of components of the ER-associated degradation (ERAD) pathway, including SEL1L, OS9, ERLEC1 and SYVN1/HRD1, which participate in the recognition and clearance of immature or misfolded proteins^49^.

Collectively, the genetic, biochemical and interaction proteomics data support a model in which structurally diverse NTD mutations converge on a common mechanism of pathogenicity involving aberrant disulfide bond formation and engagement of ER quality-control machinery. Importantly, the resulting loss of cellular transporter function does not necessarily reflect an irreversible impairment of the transport machinery itself. The ability to genetically bypass this folding checkpoint and restore transporter function identifies protein maturation and trafficking as potential points of pharmacological intervention. We therefore investigated whether this shared molecular defect could also be overcome by non-genetic means.

### Pharmacological intervention reverses a shared trafficking defect in pathogenic variants

We reasoned that NTD substitutions might perturb disulfide bond formation, for example by imposing steric constraints on cysteine alignment, thereby introducing a potentially reversible defect in protein maturation rather than irreversible structural damage. We first investigated whether lowering the culture temperature, an established strategy for correcting the trafficking of partially misfolded membrane proteins^3,50^, could promote the delivery of NTD variants to the PM. To sensitively detect changes in surface localisation, we performed immunofluorescence on non-permeabilised cells, exploiting the extracellular Strep-tag to selectively visualise the PM-localised fraction of SLC39A14. Following incubation at 30°C for 24 hours, NTD variants exhibited detectable PM staining that was absent at 37°C (Supplementary Fig. 6a). Notably, Asn102Asp, which abolishes a known N-glycosylation site^51^, exhibited a more pronounced and homogeneous response than the other variants examined. This may reflect the ability of reduced temperature to partially compensate for defects associated with the loss of glycosylation-dependent chaperone engagement^42^. Together, these observations provided independent evidence that the trafficking defect of pathogenic NTD variants is conditional and amenable to correction.

We next asked whether this molecular vulnerability could be exploited pharmacologically. PPTD, a recently described low-molecular-weight (335 g/mol) spirocyclic inhibitor of SLC39A14, is predicted to bind within the transport pore, interacting with residues involved in substrate binding^52^. Although identified on the basis of its ability to inhibit transport activity, we hypothesised that ligand binding might also stabilize the native fold of the transporter during biogenesis. Notably, previous molecular docking studies identified a putative binding mode only in the dimeric SLC39A14 structure^52^, raising the possibility that PPTD stabilises the dimer during biogenesis. Consistent with its reported inhibitory activity, PPTD conferred dose-dependent protection against manganese-induced toxicity in cells expressing wild-type SLC39A14 (Fig. 6a).

**Figure 6.**
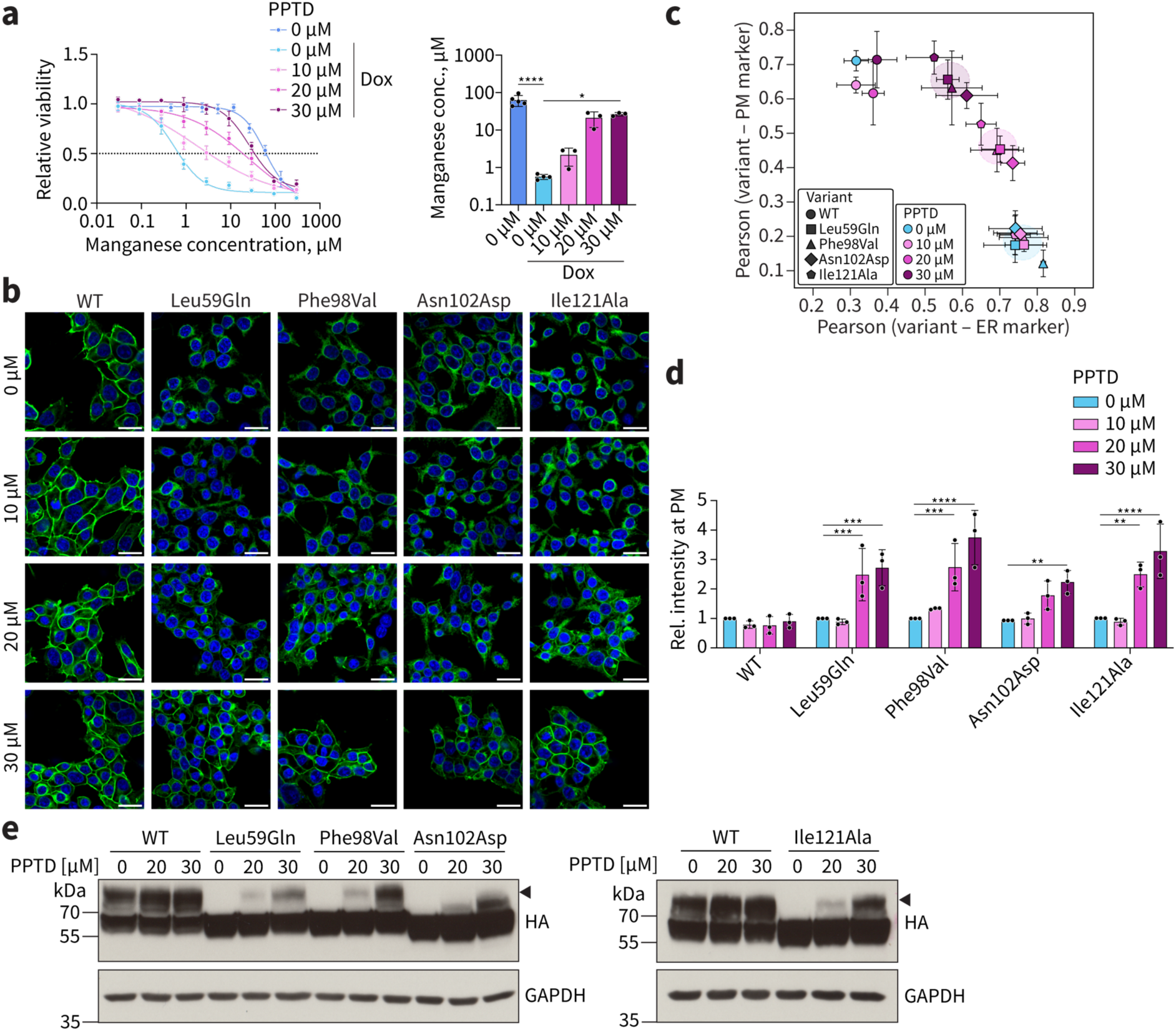
Pharmacological intervention reverses a shared trafficking defect in pathogenic variants. **a** Manganese dose–response curve of HEK293T cells expressing doxycycline-inducible SLC39A14-Strep-HA co-treated with indicated concentrations of SLC39A14 inhibitor PPTD. Bar graph shows corresponding LC_50_ values. Data are mean ± SD from at least three independent experiments. Statistical significance was determined using one-way ANOVA with Dunnett’s correction (* *p* < 0.5, **** *p* < 0.0001); only significant differences are indicated. **b** Representative immunofluorescence images of HEK293T cells expressing wild-type or NTD variants of SLC39A14-Strep-HA (green) treated overnight with the indicated concentrations of the SLC39A14 inhibitor. Nuclei are stained with DAPI (blue). Scale bar, 25 µm. **c** Scatterplot of Pearson correlation coefficients between the SLC39A14-Strep signal and either a plasma-membrane marker (y-axis) or an endoplasmic-reticulum marker (x-axis) for NTD variants shown in Fig. 6b. Data are mean ± SD from three independent experiments. Dashed, shaded circles indicate the concentration-specific root-mean-square radial dispersion of mutant variants around their population centroid. Circles are descriptive measures of spatial variability and do not represent confidence intervals. **d** SLC39A14-Strep-HA intensity at the segmented plasma membrane, relative to the untreated condition. Data are mean ± SD from three independent experiments. Statistical significance was determined using two-way ANOVA with Dunnett’s correction (** *p* < 0.01, *** *p* < 0.001, **** *p* < 0.0001); only significant differences are indicated. **e** Western blot analysis of HEK293T cells expressing wild-type or variant SLC39A14-Strep-HA and treated overnight with the indicated concentrations of the SLC39A14 inhibitor. SLC39A14 was detected with anti-HA antibody, and GAPDH served as a loading control. Arrowheads indicate the appearance of higher-molecular-weight bands upon drug treatment.

We therefore investigated whether PPTD could act as a pharmacological corrector of NTD variant trafficking. Following overnight treatment, PM localisation became detectable at 20 µM PPTD and approached that of wild-type SLC39A14 at 30 µM, as determined by colocalisation with PM and ER markers (Fig. 6b, 6c). This was accompanied by an approximately three- to fourfold increase in PM signal intensity relative to untreated cells (Fig. 6d). Asn102Asp exhibited a significant but somewhat less pronounced response, potentially reflecting the additional consequences of disrupting N-glycosylation at this position. Thus, despite their distinct amino-acid substitutions, multiple pathogenic variants responded to a common pharmacological intervention.

To explore the specificity of this effect, we examined whether PPTD could similarly correct the trafficking of an ER-retained variant of SLC4A4, a structurally unrelated transporter. No correction was observed (Supplementary Fig. 6b). Further, treatment with 4-phenylbutyric acid (4-PBA), a broadly acting chemical chaperone previously shown to correct trafficking defects in other transporters^53^, failed to rescue SLC39A14 NTD variants (Supplementary Fig. 6c). These observations argue against a general, non-specific improvement of cellular proteostasis and are consistent with a ligand-mediated correction mechanism.

We next examined whether pharmacologically rescued variants exhibited evidence of post-translational maturation accompanying their restored PM localisation. SLC39A14 undergoes N-glycosylation and is predicted to harbour additional post-translational modifications (PTMs), including ubiquitination and phosphorylation^54^. PNGase F treatment confirmed glycosylation of wild-type SLC39A14 in our experimental system (Supplementary Fig. 6d). Untreated NTD variants lacked the higher-molecular-weight species observed for wild-type SLC39A14, whereas treatment with PPTD restored this species at concentrations of 20 µM and above, consistent with renewed post-translational processing (Fig. 6e). Asn102Asp, lacking the glycosylation site itself, instead showed a band at slightly lower molecular weight, potentially reflecting the additional, non-glycosylation PTMs also present in the WT and other variant bands. Together with the localisation data, these findings support the progression of pharmacologically rescued variants through the secretory pathway.

Collectively, these results demonstrate that genetically diverse pathogenic SLC39A14 variants sharing a molecular defect in protein maturation are amenable to a common pharmacological correction of trafficking. Remarkably, a ligand identified through its inhibitory effect on transport activity can exert a beneficial effect on transporter biogenesis. This distinction between the pharmacology of protein maturation and that of substrate transport reveals a largely unexplored dimension of SLC pharmacology. More broadly, our findings provide proof of principle that mechanistic interrogation of mutational landscapes can identify classes of pathogenic transporter variants amenable to shared pharmacological interventions.

## Discussion

The therapeutic landscape of genetic diseases is increasingly shaped by the possibility of restoring, rather than replacing, the function of genetically impaired proteins^3,4,55^. However, rational exploitation of this opportunity requires an understanding of the molecular determinants that distinguish pharmacologically addressable defects from irreversible loss of function. This challenge is particularly relevant to the SLC superfamily, which comprises more than 450 transporters, a substantial proportion of which are associated with human disease^1^. Yet, comprehensive mutational studies of SLC transporters remain rare^40,43^. Here, using SLC39A14 as a paradigm, we illustrate how systematic mutational profiling, combined with mechanistic characterisation, can reveal shared and potentially reversible mechanisms of transporter dysfunction. The scan identified the extracellular N-terminal domain (NTD) as a hotspot for detrimental variants, and follow-up experiments implicated aberrant disulfide bond formation in their ER retention. Notably, NTD variants regained transport activity once genetically relocalised to the plasma membrane, and plasma membrane localization could also be pharmacologically restored using a small-molecule ligand. Our findings extend the utility of deep mutational scanning beyond the interpretation of genetic variation towards the identification of molecular determinants of pharmacological rescuability.

The presence of a domain so highly sensitive to loss-of-function mutations suggests it confers a functional advantage; indeed, the extracellular NTD is present, albeit with variable size, across all nine LIV-1 subfamily members of the 14 human SLC39 transporters^23^. In the homologs SLC39A8 and SLC39A4, NTD removal does not abolish transport activity, though both show reduced Vmax activity relative to WT, while SLC39A4-ΔNTD additionally shows altered surface expression^46,47^. We similarly found that the SLC39A14-ΔNTD mutant showed only partial plasma membrane localization and retained transport activity in our viability-based assay—though as this assay may not fully resolve modest differences in transport kinetics, our results do not exclude a reduction in Vmax similar to that seen in other homologs. Together, these findings indicate that the NTD is not strictly required for transport, but may instead contribute to transport efficiency, folding, or dimerization. Whether a similar phenotype occurs upon endogenous NTD deletion remains to be determined. Beyond its structural contribution, the NTD also appears to serve a regulatory role: NTD glycosylation regulates SLC39A14 surface expression in response to iron levels, and the NTD of SLC39A4 undergoes proteolytic cleavage in response to declining zinc levels, together suggesting that this domain may broadly link metal status to transporter surface expression across the LIV-1 subfamily^51,56^.

This domain is also a hotspot for pathogenic mutations across several LIV-1 members. For example, NTD mutations in SLC39A4 cause acrodermatitis enteropathica, a zinc deficiency disorder, in SLC39A5, high myopia, and in SLC39A8, congenital disorder of glycosylation type II^57–59^. The NTD cysteine residues are highly conserved across mammals, and all the transporters mentioned above are predicted to form disulfide bonds within this domain^23^. Indeed, NTD mutations in both SLC39A8 and SLC39A4 have similarly been shown to cause ER retention, suggesting that the model of NTD-driven pathogenicity we describe here may generalize across the LIV-1 subfamily^29,59^. This raises the possibility that pharmacological rescue of trafficking represents a broadly applicable therapeutic strategy for NTD variants in this subfamily. Consistent with this, a recent study identified a small molecule capable of increasing the activity of pathogenic SLC39A8 variants^60^. The compound used in our study, by contrast, is itself an inhibitor and was not intended as a therapeutic candidate. Rather, it served as a proof of concept, demonstrating that NTD variants can be pharmacologically rescued to the plasma membrane, independent of the precise underlying mechanism.

An important implication of our findings is that the severity of a functional defect does not necessarily predict its amenability to pharmacological rescue. Indeed, variants that appear completely non-functional in a cellular assay may retain substantial intrinsic molecular competence, as illustrated by the recovery of transport activity following genetic bypass of the N-terminal folding checkpoint in SLC39A14. Conversely, variants that preserve protein abundance and localisation may harbour defects in substrate recognition or translocation that require fundamentally different pharmacological interventions. Thus, pathogenicity and rescuability represent distinct dimensions of genetic variation. Systematic profiling of both dimensions could provide a rational basis for identifying therapeutic opportunities that would remain invisible to conventional variant-effect prediction or functional assays alone.

Restorative pharmacology can be conceptualised as the manipulation of the energetic, conformational and cellular constraints that determine the functional availability of a protein. Small molecules may stabilise native or near-native conformations, facilitate protein maturation and assembly, modulate conformational transitions or alter engagement with cellular quality-control machinery^4,61^. The observation that an inhibitor of SLC39A14 can promote plasma membrane localisation of pathogenic variants illustrates that the pharmacology of protein biogenesis can be distinct from the pharmacology of protein activity. This distinction expands the conceptual space for drug discovery, suggesting that ligands initially identified through conventional activity-based assays may reveal additional pharmacological properties relevant to the restoration of genetically impaired proteins.

Pooled experimental assays for variant classification have their own limitations^62^. These include finite-sample effects from sequencing noise, and the trade-off between assay throughput and sensitivity: here, we used cellular sensitivity to manganese as an indirect readout of transporter function, whose dynamic range is shaped by both the manganese concentration and the timepoint of selection. Consequently, our assay is not tailored to detect gain-of-function variants, which may be equally pathogenic^63^. Furthermore, the high overexpression levels used in our system may mask additional mechanisms of pathogenicity, such as effects on translation or transcript stability, or may obscure variants with only minor effects on transport, potentially explaining the two patient variants missed by DMS.

Future studies could address several of these limitations. Assessing variants at endogenous expression levels, for example via saturation genome editing, would additionally capture effects on gene expression and splicing^64^. Incorporating additional readouts, such as protein abundance, surface expression, and transport activity across a range of substrate concentrations, would help further resolve distinct mechanisms of pathogenicity, as would directly assessing the impact of variants on protein–protein interactions^65–67^. The impact of mutations on subcellular localization should further be addressed in a context of polarized cells, as SLC39A14 is specifically targeted to basolateral membrane of hepatocytes, for example^17,68^. Finally, beyond the scope of this study, extending this approach to SLC39A14’s other substrates—zinc, iron, and cadmium—could reveal the molecular basis of substrate selectivity, providing a foundation for the rational design of synthetic transporters^69–71^.

We propose that the systematic characterisation of disease-associated proteins should extend beyond mapping the functional consequences of genetic variation to mapping the molecular determinants of their rescuability. Integrating mutational landscapes with orthogonal measurements of protein abundance, localisation, molecular interactions, conformational stability and responses to chemical perturbation could enable the classification of pathogenic variants according to shared therapeutic vulnerabilities. Such a framework would shift the emphasis of drug discovery from individual mutations towards mechanistically defined classes of molecular defects, potentially expanding the therapeutic reach of individual pharmacological agents across genetically heterogeneous patient populations. Our study provides a proof of principle for this approach and establishes a conceptual foundation for the rational development of restorative pharmacology across the SLC superfamily.

## Material and Methods

### Plasmids

The G273A_AttB_sGFP-PTEN-IRES-mCherry-P2A-HygroR was a gift from the laboratory of K. Matreyek. The codon optimized h*SLC39A14* coding sequence was previously generated by the RESOLUTE consortium. The pCMV-eeBxb1 plasmid (Addgene #222339) was a gift from the laboratory of G. Winter.

The attB_Strep_HA-SLC39A14-IRES-Puro plasmid was generated from G273A_AttB_sGFP-PTEN-IRES-mCherry-P2A-HygroR by replacing mCherry-P2A-HygroR with a Puromycin resistance cassette and the sGFP-PTEN with the h*SLC39A14* coding sequence and with C-terminal STREP II and HA tags.

The attB_Strep_HA-SLC39A14-IRES-Puro plasmid was used as a template to generate the single variants via site-directed mutagenesis using the Q5 polymerase (New England Biolabs #M0491L) and mutagenic, overlapping primers.

### DMS library design

The DMS library was assembled from mutagenic inserts following the DIMPLE^31^ protocol using the codon-optimized h*SLC39A14* coding sequence encoding the ZIP14B (Q15043-1) isoform. The mutagenic oligo pool was designed using the DIMPLE interface with these parameters: 227 nts oligo length, 4 nts fragment overlap, BsmBI-compatible overhangs, avoidance of EcoRI/NotI/BsmBI sites, maximized nucleotide change, and inclusion of stop codons and synonymous mutations at every position. The oligo pool spans the full 492-amino-acid SLC39A14 sequence across 9 tiled regions, yielding 10,296 total oligos— 21 variants per site, except for the 16 tryptophan and methionine residues (20 variants each, lacking a synonymous codon), plus the WT sequence.

### DMS library cloning

The mutagenic oligos were purchased from Agilent as a SurePrint HiFi oligo pool, containing the 9 subpools which span the SLC39A14 sequence in 9 tiled regions. The oligo pool was resuspended in IDTE buffer (IDT, #11-01-02-05) and diluted to a final concentration of 10 ng/µl. The cloning approach was adapted from DIMPLE with minor variations. In short, each subpool was amplified with subpool-specific primers and cloned via Golden Gate into an attB_Strep_HA-SLC39A14-IRES-Puro plasmid with the corresponding region replaced by a spacer sequence flanked by BsmBI sites. In more detail, the oligo subpools were amplified using PrimeSTAR GXL polymerase (Takara, #R050A) with 200 µM dNTPs, 0.8 µM primers, 10 ng oligo pool, and 1.25 U polymerase. PCR conditions: 15 cycles of 98°C for 10 s, 60°C for 15 s, 68°C for 60 s. The reactions were gel-purified from a 3.5% low-melting agarose gel (Cast NuSieve GTG Agarose, Lonza, #50081) in 1× TBE using the Monarch Spin DNA Gel Extraction Kit (NEB, #T1120S). Amplified oligo pools (100 fmol) were assembled into target plasmids (25 fmol) using the BsmBI NEBridge Golden Gate Assembly Kit (NEB, #E1602) in 20 µl reactions. Cycling conditions: 30 cycles of 42°C for 5 min and 16°C for 5 min, followed by 65°C for 10 min (ligase inactivation), 55°C for 15 min (final digestion), and 80°C for 20 min (BsmBI inactivation). Reactions were purified with AmpliClean beads (NimaGen, #AP-005) and eluted in 6 µl water. One µl was transformed into 25 µl Endura electrocompetent cells (BioSearch Tech., #60242-2) per the manufacturer’s protocol, with two transformations per subpool. Post-recovery, cells were diluted 1:100 into 200 ml LB + carbenicillin and grown overnight at 32°C. Serial dilutions were plated on carbenicillin LB agar to confirm ≥500× variant coverage throughout cloning. The cultures were harvested the following day and the plasmid sublibraries were purified using the Midiprep Plasmid Plus kit (QIAGEN, #12945), followed by purification with AmpliClean beads (NimaGen, #AP-005).

### Variant barcode integration into the DMS library

An 18-nt random variant barcode was inserted into the cloned library via restriction digestion. The barcode oligo (5’-atctgaattcaNNNNNNNNNNNNNNNNNNgaagaagagtactgacttgagcgctgcggccgctact-3’; IDT) was generated by Klenow fragment fill-in (NEB, #M0210S) using the primer 5’-agtagcggccgcagcgctc-3’. Fill-in protocol: Annealing (10 µM barcode oligo, 125 µM primer, 2 µl CutSmart buffer, water to 20 µl; 98°C 3 min → 25°C at −0.1°C/s), fill-in (3 µl Klenow, 0.3 mM dNTPs (NEB, #N0447S), 25°C 15 min, 75°C 20 min → 37°C at −0.1°C/s). The product was digested with EcoRI-HF (NEB, #R3101L) and NotI-HF (NEB, #R3189L), then purified using the QIAquick Nucleotide Removal Kit (QIAGEN, #28306).

The barcode oligo was then cloned into the nine individual DMS sublibraries. The nine DMS sublibraries were digested with EcoRI-HF (NEB, #R3101L) and NotI-HF (NEB, #R3189L), then gel-purified using the Monarch Spin DNA Gel Extraction Kit (NEB, #T1120S). The digested barcode oligo (0.14 pmol) was ligated into the linearized sublibrary plasmid (0.02 pmol) using T4 DNA ligase (NEB, #M0202L; 400 U in 20 µl, 25°C for 2 h), followed by purification with AmpliClean beads (NimaGen, #AP-005). One µl was transformed into 25 µl Endura electrocompetent cells (BioSearch Tech., #60242-2) per manufacturer’s protocol (two transformations per sublibrary). Post-recovery cultures were plated on carbenicillin LB agar and incubated overnight at 37°C. Colonies were scraped to achieve ∼60× barcode coverage per variant, then grown in 1 L LB + carbenicillin (37°C, 3–4 h, OD600 = 3.0). Sublibraries were purified using the Plasmid Plus Maxi Kit (QIAGEN, #12963), followed by AmpliClean bead cleanup. Libraries were quantified with Qubit dsDNA HS Assay Kit (Invitrogen, #Q32851) and pooled in equimolar ratios to generate the final DMS library.

### PacBio library preparation

The final attB_Strep_HA-SLC39A14-IRES-Puro DMS library was linearized with NotI-HF (NEB, #R3189L) and purified using AmpliClean beads (NimaGen, #AP-005). 10 µg of linearized library was submitted for PacBio long-read sequencing on the PacBio Revio system.

### PacBio long-read sequencing analysis

To map barcodes to unique amino acid variants of the human SLC39A14 gene, PacBio HiFi sequencing data were processed using the Pacybara pipeline^72^ (https://github.com/rothlab/pacybara). The amplicon library contained an 18-nucleotide degenerate barcode sequence positioned downstream of the *SLC39A14* coding sequence for variant tracking.

HiFi reads were analyzed using Pacybara with the following key parameters: minimum barcode quality score of 36, maximum of 5 low-quality bases allowed per barcode (MAXQDROPS=5), and a minimum variant base call quality score of 32. For barcode clustering, the uptag clustering mode was used with a minimum Jaccard coefficient of 0.2 for cluster merging, requiring at least 1 variant match between clusters. A maximum of 1 error was permitted between barcode reads for grouping (MAXDIFF=1).

The open reading frame coordinates of SLC39A14-Strep-HA (positions 4433–6124 of the amplicon, corresponding to 1692 bp encoding 563 amino acids) were used to call variants and generate HGVS-formatted annotations. From 1,952,150 clones passing quality filters, 1,238,750 were useful clones (non-frameshift, non-indel, not-WT). Of these, 1,195,292 were single amino acid substitutions with unique barcode-to-variant associations and without barcode collisions. In total, unique barcodes were successfully mapped to 99.9% of all possible single amino acid substitution variants of the *SLC39A14* gene.

### Cell lines

The HEK293T lentiviral landing pad (LLP) cell line with doxycycline–inducible expression, containing the BxB1 serine integrase recombination site (HEK293T LLP-iCasp9-Blast) was previously described and obtained from K. Matreyek’s laboratory^73^. HEK293T-based lines were grown in Dulbecco’s modified Eagle medium (Sigma-Aldrich, D5796) supplemented with 10% fetal calf serum (BioWest, S1810-500), 1% penicillin, and 1% streptomycin (Sigma-Aldrich, P4333) under standard conditions (37°C, 5% CO₂).

HEK293T cells expressing individual SLC39A14 variants were produced via co-transfection of attB_Strep_HA-SLC39A14-IRES-Puro variant plasmids with pCMV-eeBxb1. Briefly, HEK293T LLP-iCasp9-Blast cells were seeded at 300,000 cells/well in six-well plates in complete medium. The next day, 1.12 µg attB plasmid and 80 ng eeBxb1 plasmid were co-transfected with FuGENE 6 (Promega, E2691) for 24 h following the manufacturer’s instructions, omitting penicillin/streptomycin during transfection. Cells were then induced with 1 µg/ml doxycycline for 24 h and selected with doxycycline plus 1 µg/ml puromycin for 4 days. The cells were cultured in doxycycline and puromycin-containing medium throughout the experiments.

For SLC39A14 DMS library-expressing HEK293T cells, 7 × 10^6 cells were seeded into 15-cm dishes. The following day, 21 µg attB_Strep_HA-SLC39A14-IRES-Puro DMS library plasmid and 1.5 µg pCMV-eeBxb1 were co-transfected using 60 µg PEI for 6 h without antibiotics. Cells recovered overnight in full medium, followed by 24 h in 1 µg/ml doxycycline-containing medium and 3 days of selection with doxycycline plus puromycin. Doxycycline and puromycin were maintained in the culture medium throughout the experiment. A variant coverage of ≥350× was maintained throughout the whole screen.

### DMS metal treatment

HEK293T cells expressing the SLC39A14 DMS library were seeded in 15-cm dishes in complete medium containing 1 µg/ml doxycycline and 1 µg/ml puromycin, maintaining ≥350× variant coverage. The next day, the medium was supplemented with 0 or 10 µM MnCl₂ (Sigma-Aldrich, #M3634). Every 48 h, cells were passaged into fresh corresponding medium, with 10 × 10⁶ cells harvested by trypsinization for gDNA isolation at timepoints 0, 48 h, and 96 h. Harvested cells were washed with PBS and snap-frozen in LN₂. Cell pellets were subsequently processed using the DNeasy Blood & Tissue Kit (QIAGEN, 69506) following the manufacturer’s protocol. The experiment was conducted in triplicate.

### NGS preparation

The gDNA samples from the SLC39A14 DMS screen were prepared for Illumina sequencing through two-step PCR amplification. In the first PCR, the cassette containing the *SLC39A14* cDNA and the linked variant barcode was amplified from the landing pad using a forward primer annealing upstream of the recombination site (outside the landing pad) and a mixture of eight reverse primers introducing a stagger sequence. In a 100 µl reaction, 0.2 mM dNTPs, 1.2 µl Q5 polymerase (NEB, #M0491L), 0.5 µM primer mix, 5 µg gDNA, and 20 µl high GC enhancer buffer were used with the following cycling conditions: 98°C for 30 s; 25 cycles of 98°C for 10 s, 67°C for 30 s, and 72°C for 1 min 20 s; followed by 72°C for 2 min. A total of 40 µg gDNA was amplified per sample, and PCR products were then purified using AmpliClean beads (NimaGen, #AP-005). Illumina handles and indexes were added via a second PCR. Briefly, 20 ng purified first-PCR product was barcoded in a 25 µl reaction containing 0.2 mM dNTPs, 0.25 µl Q5 polymerase (NEB, #M0491L), and 0.5 µM indexing primers using the following conditions: 98°C for 30 s; 10 cycles of 98°C for 10 s, 71°C for 30 s, and 72°C for 30 s; followed by 72°C for 2 min. Products were purified with AmpliClean beads (NimaGen, #AP-005). Barcoded libraries were pooled and sequenced on an Illumina NovaSeq platform at the Biomedical Sequencing Facility (BSF at CeMM; https://www.biomedical-sequencing.org/) using 100-bp paired-end reads at ∼400× coverage per variant.

### Analysis of DMS screen

Variant barcodes were extracted from raw sequencing files by converting BAM to FASTQ using samtools, merging paired-end reads with BBMerge from BBtools and trimming adapters with cutadapt^74–76^. Read counts per variant and timepoint were then determined using Enrich2^77^. Missing variant counts were set to zero. For each timepoint and replicate, a count table was generated consisting of the variant count paired with a single representative barcode per variant. This barcode-count table was then used as input for a second Enrich2 run to compute variant scores across timepoints via weighted linear regression with wild-type normalization. The functional score was defined as the negative of the Enrich2-derived score (score × −1).

### Immunofluorescence

Immunofluorescence staining was performed as described previously^43^. The cells were seeded at 15,000 cells per well on poly-lysine–coated (Sigma-Aldrich #P6282) 96-well plates (PerkinElmer #6005550) and cultured for 24 hours with or without 1 μg/ml doxycycline and 1µg/ml puromycin to induce *SLC39A14* expression. The cells were fixed in ice-cold methanol for 10 min at −20°C and rehydrated in PBS for 10 min at room temperature. For immunostaining in non-permeabilized conditions, cells were fixed with 4% methanol-free PFA for 10 minutes at 37°C. Cells were then blocked for 1 hour in PBS containing 5% bovine serum albumin (Sigma-Aldrich #A3912). Primary antibodies, diluted in blocking solution, were applied for 2 hours at room temperature using Strep-Tactin XT DY-488 (IBA Lifesciences, #2-1562-050, 1:500), SLC1A5/ASCT2 (D7C12, rabbit, Cell Signaling Technology, #8057, 1:300) and Calreticulin (D3E6, rabbit, Cell Signaling Technology, #12238, 1:400). Afterward, the cells were washed with blocking solution and incubated for 1 hour at room temperature with secondary antibody goat anti-rabbit Alexa Fluor 568 diluted to 1:1000 in blocking solution (Invitrogen, #A-11011). Nuclei were stained with 10 μM DAPI (Sigma-Aldrich, #D9542) in PBS for 15 min at room temperature. For the non-permeabilized conditions, the plasma membrane was stained using WGA-Alexa647 (1:10,000, Invitrogen, #W32466) for 10 minutes at RT. Images were acquired at 40× magnification on a PerkinElmer Opera confocal microscope with ∼10 fields captured per well. Images were analysed using Fiji (version 1.54) with macros previously described^78,79^.

### Manganese dose–response curves

HEK293T cells expressing SLC39A14 variants were seeded at 6,000 cells per well onto poly-lysine-coated (Sigma-Aldrich, #P6282) black 96-well plates (PerkinElmer, #6005550) with or without 1 µg/ml doxycycline and 1 µg/ml puromycin. The following day, cells were treated with a MnCl₂ (Sigma-Aldrich, #M3634) gradient in medium supplemented with doxycycline and puromycin for 48 hours, after which viability was measured using CellTiter-Blue (Promega, #G8080) per the manufacturer’s protocol on a SpectraMax i3x plate reader (Molecular Devices). Background (no-cell) values were subtracted from each condition, data were normalized to the untreated control, and four-parameter sigmoidal curves were fitted using GraphPad Prism (v10.1.1); assays were performed in at least two technical replicates, with results shown as mean ± SD from ≥3 biological replicates. We derived a normalized activity score from the dose-response curves, calculated as 100 × [log_10_(LC_50_ WT-Dox) − log_10_(LC_50_ variant)] / [log_10_(LC_50_ WT-Dox) – log_10_(LC_50_ WT+Dox)], where LC_50_ WT-Dox and LC_50_ WT+Dox represent the average LC_50_ of uninduced and induced wild-type SLC39A14, respectively.

### ICP-MS measurements

To quantify total cellular metal content, 7×10^6^ cells expressing SLC39A14 variants were seeded into 15 cm dishes in complete medium supplemented with 1 µg/ml doxycycline and 1 µg/ml puromycin. After 48 hours, cells were harvested by trypsinization (pooling two plates per cell line), washed three times with ice-cold PBS, pelleted, weighed, and flash-frozen in liquid nitrogen. Samples were analyzed at the BOKU Core Facility Mass Spectrometry, where they underwent microwave-assisted digestion (Anton Paar MW7000 system) in nitric acid/hydrogen peroxide, followed by quantification via iCAP quadrupole ICP-MS (Thermo Fisher Scientific) in kinetic energy discrimination mode using a helium-filled collision cell (4.0 ml/min) and multi-element standard calibration.

### Extraction and classification of clinical variants from ClinVar and gnomAD

ClinVar variant summary data were filtered for SLC39A14 variants on the GRCh38 assembly. Only records with complete and standardized genomic information, meaning with valid VCF-normalized genomic coordinates and reference and alternate alleles were retained. Variants were annotated with the Ensembl Variant Effect Predictor (VEP) using transcript-level, HGVS, canonical-transcript, MANE, and protein-consequence annotations. Annotations were restricted to transcript ENST00000381237, corresponding to the Q15043-1 SLC39A14 isoform used in the DMS. Missense, synonymous, and stop-gained variants were retained for protein-level analyses; complex variants, including indels and frameshift variants, were excluded.

gnomAD variants were restricted to ENST00000381237 and missense, synonoymous, and stop-gain variants were retained. ClinVar and gnomAD variants were merged using genomic coordinates and alleles and combined using an outer merge, resulting in 815 allele-level variants (630 gnomAD-only, 35 ClinVar-only, 150 gnomAD and ClinVar), encoding for 748 unique protein-level variants (569 gnomAD-only, 27 ClinVar-only, 152 gnomAD and ClinVar), of which 745 were associated to a DMS functional score (clinical variants absent in DMS screen are Glu275Glu, Val301Val, Phe378Phe). For the allele-frequency analysis, multiple genomic alleles encoding the same protein change were collapsed using the maximum observed gnomAD allele frequency. Variants with a reported non-zero gnomAD allele frequency and an available DMS functional score were retained, yielding 718 unique protein variants. For the clinical-significance analysis, 745 variants were grouped into clinical-significance categories provided by ClinVar; variants with multiple, discordant classifications were removed (i.e, Pro8Pro) and variants without a usable ClinVar classification, including gnomAD-only variants, were designated *uncategorised*. Protein changes with discordant ClinVar classifications across genomic alleles were excluded.

### Classification of SLC39A14 variants with Gaussian Mixture Model

Read counts were summed across three replicates at each timepoint. A pseudocount of 1 was added, counts were converted to frequencies within each timepoint, and each variant’s change was expressed as log2 fold change at timepoints 1 and 2 (2 and 4 days of treatment) relative to timepoint 0. We fitted a three-component Gaussian mixture model to these paired fold-changes (full covariance, 10 initializations, random seed 42) and assigned each variant to its most probable component. Synonymous and stop-gain variants served as reference populations. The component containing most synonymous variants (466 of 470) was called functional, the one containing most stop-gain variants (478 of 491) nonfunctional, and the third intermediate. The intermediate component (2101 of 10,290 variants) lay between the two reference populations and contained almost no controls (4 synonymous, 10 stop-gain variants). Bayes information criterion (BIC) continued to decrease up to five components (two to six tested). However, the additional components mainly split the functional and intermediate populations and did not separate the controls more cleanly, so we kept three classes.

### SLC39A14 structure prediction

We used an in-house implementation of the AlphaFold v3.0 software to predict the structure of SLC39A14 homodimer used for subsequent stability analysis of variants^80^. We generated five ranked models per complex. All models had average pLDDT scores higher than 0.75 and ipTM ≥ 0.3. To avoid low-confidence regions in the final structure models, the N- and C-terminal were iteratively trimmed until the mean pLDDT exceeded 70 across a five-residue sliding window^81^.

Because we wanted to inspect stability differences caused by mutations, each structure was further refined using 10 ns molecular dynamics (MD) using AMBER2024 and the ff14SB force field^82,83^. Each complex was prepared under periodic boundary conditions using pdb4amber and ParmEd, solvated in a truncated octahedral TIP3P water box with neutralizing Na+ and Cl– ions, PME electrostatics, and SHAKE hydrogen constraints^84^. Each system underwent 40,000 steps energy minimization, restrained NVT heating from 0 to 300 K (Langevin thermostat, 5 ps^−1^, 1 fs timestep), NVT and NPT equilibration of 500 ps each, with gradually released restraints at 2 fs, followed by a 10 ns NPT production run at 300 K and 1 bar.

### Stability analysis of variants

We used the generated SLC39A14 structure model to predict changes of thermodynamic stability caused by single–amino acid substitutions using the software FoldX^85^. The computational pipeline consists of three main steps. First, we used the routines *QualityAssessment* and *ReconstructSidechains* to identify erroneous side chains and reconstruct residues with missing atoms. Reconstructed versions of the input structure were optimized using the routine *RepairPDB*, which carries out a local optimization by exploring sequential movements of residue side chains. Second, we used the routine *BuildModel* to construct comparative models for all single possible mutations at every site of the protein. Error is estimated by modeling each mutant, five times. Third, we estimated the change in thermodynamic stability (ΔΔG) caused by a mutation to residue a, at position r, with respect to the input structure (wt), as: ΔΔG = ΔG_r;a_ – ΔG_r;wt_. To identify key residues for the stabilization of the homodimer, we also studied the effect of a given variant (*r*) on the stability of the monomer (m) with respect to the dimer (d), as: ΔΔG = ΔG_r;d_ – ΔG_r;m_.

### Evolutionary rate and surface accessibility

To explore the overall evolutionary conservation of the SLC39A14 gene, we estimated the total evolutionary rate per site. To do this we used the orthologous group of SLC39A14, composed of 155 sequences, spanning Bilateria (OMA July 2024 release) to construct a structure-guided multiple sequence alignment^86^. We used Promals3D and the structure model of SLC39A14 as a reference^87^. We estimated the evolutionary rate per site using the software rate4site, with default parameters^88^. Per-residue solvent-accessible surface area (SASA) was calculated for the AlphaFold3 homodimer structure using PyMOL, and values were averaged across both monomers at each position. Relative solvent accessibility (RSA) was determined by normalizing averaged SASA to residue-specific maximum theoretical values and capping values at 100%. Residues were classified as buried (RSA < 25%) or exposed (RSA ≥ 25%)^89^.

### Affinity purification of SLC39A14

The affinity purification of SLC39A14 was performed as previously described^79^. In short, HEK293T cells expressing doxycycline-inducible, C-terminally Strep-HA-tagged SLC39A14 (wild type, Phe98Val, Cys91Ala) or HEK293 JumpIn GFP-Strep-HA (negative control) were lysed with freshly prepared lysis buffer 50 mM HEPES pH 8.0, 150 mM NaCl, 5 mM EDTA, 0.5% NP-40, 1× protease inhibitor cocktail (1μg/mL Leupeptin, Roche, 11 034 626 001; 1μg/mL Aprotinin, Roche, 10 981 532 001; 10 μg/mL Trypsin inhibitor, Roche, 10 109 886 001), 1 mM PMSF (BioChemica, A0999.0005), 1× phosphatase inhibitor cocktails 2 and 3 (Sigma, P5726, P0044), 1:25,000 avidin (IBA, 2-0204-015) for 30 min on ice. Lysates were cleared at 14,000 × g for 20 min at 4 °C and incubated with 150 µl of pre-equilibrated Strep-Tactin 4Flow high-capacity resin (50% suspension, IBA, 2-1250) for 2 h at 4 °C under rotation. Beads were collected at 1,000× rpm for 1 min at 4 °C, washed twice with 1 ml lysis buffer, transferred to Bio-Rad mini spin columns (732-6207) and washed three times with 1 ml wash buffer (50 mM HEPES pH 8.0, 150 mM NaCl, 5 mM EDTA) by gravity flow. Bound proteins were eluted in 125 µl 2% SDS-containing wash buffer for 15 min at room temperature. Three biological replicates were processed per variant. A QC Western blot was performed to assess enrichment before further sample processing for MS.

### MS data acquisition

LC–MS/MS analysis was performed on a Orbitrap Fusion Lumos Tribrid Mass Spectrometer (Thermo Scientific) coupled to a nano-flow Ultimate 3000 RSLC nano system HPLC (Thermo Scientific) interfaced with a Nanospray Flex Ion Source. Peptides were trapped (PepMap™ Neo C18, 5 μm, 5 × 0.3 mm, Thermo Fisher Scientific) at a flowrate of 5 μl/min in HPLC grade water with 0.1% (v/v) TFA. After loading, the trap column was switched in-line. Peptides were separated by reversed phase chromatography over an analytical column (ReproSil Pur C18-AQ, 3 μm, Dr. Maisch, 500 mm × 75 μm, self-packed) kept at 50 °C with a 90-min gradient from 4 to 36% acetonitrile at a flow rate of 300 nl/min using solvent A (0.4% FA in water) and solvent B (0.4% FA in 90% ACN). Eluted peptides were ionized in a positive mode (1.8 kV). Data acquisition was performed in cycle-time-based data dependent acquisition (DDA) mode. The cycle time was set to 2 seconds. Full TFMS scans were acquired with a m/z range of 360–1300 m/z at a resolution of 60,000. AGC was set to a target of 4 × 10^5^ with a max. injection time of 50 ms. For precursor ion selection, the minimum intensity was set to 2 × 10^4^ and only ions with a charge state of 2+ to 6+ were included. Dynamic exclusion was set to 30 s, with a mass tolerance of ±10 ppm. Precursors were fragmented by HCD, with a normalized collision energy of 30%. The quadrupole isolation window was set to 1.3 m/z. AGC target was set to 5 × 10^4^ with a maximum injection time of 54 ms and an orbitrap resolution of 30,000.

### MS data processing

MS raw files were searched with FragPipe (v23.1) using as search engine MSFragger (version 4.4.1)^90,91^. The peptide identification search was performed against the canonical human proteome obtained from UniProtKB (downloaded on the 2026-09-09, status reviewed) supplemented with common lab contaminants. The workflow was built on the LFQ-MBR workflow, with several adaptions. In brief, search parameters were set to strictly trypsin for enzymatic cleavage, allowing for up to two missed cleavage-sites, with carbamidomethylation on cysteine residues as static modification. As variable modifications oxidations on methionine and N-terminal acetylation were set. A maximum of three variable modifications per peptide was set. Mass tolerance was set to 20 ppm for precursor and fragment ions respectively. The peptide length was restricted from seven to 50. Peptide mass range was set to default (500 – 5000 m/z). MSBooster^92^ (v1.3.17) was enabled using DIA-NN (version 1.8.2 beta 8). PSM assignment validation was performed with Percolator using default parameters and all PSMs with q<0.01 were retained. Protein inference was performed with ProteinProphet with a 1%protein FDR^93^. Protein abundances were obtained via the tool IonQuant (version IonQuant-1.11.20) with default parameters^94^. Match between runs was disabled. Of note, no blinding was performed in this study. All analyses were conducted without blinding.

### Analysis of AP-MS data

Protein abundances were normalized by total-sum scaling, with each sample and GFP control scaled to the median total protein intensities across all samples. Next, missing protein-abundances were imputed using a low-abundance random imputation approach. For this, protein abundances of all measured proteins across all samples and GFP controls were first log2-transformed, and the mean and standard deviation of the lowest 5% of observed log2-transformed values across all samples and negative controls were estimated. Missing values were then replaced with random values drawn from a normal distribution with these parameters. A reproducibility filter was applied to reduce sparse quantifications. For all conditions, only proteins quantified in at least two biological replicates within the respective conditions were retained for further analysis. No reproducibility filter was applied to the GFP negative-control samples.

Differential protein abundance analysis was performed using the limma R package^95^. For this a group-wise linear model was employed, with WT, C91A, F98V, and GFP negative-control samples included as separate groups. Pairwise contrasts were specified to compare each experimental condition with GFP controls. Variance estimates were moderated using empirical-Bayes approach^96^. Resulting p values were adjusted for multiple testing using the Benjamini-Hochberg approach. Proteins were considered significantly enriched when their abundance was increased by at least a log2FC > 2 against GFP negative controls and an adjusted p-value below 0.01. Significantly enriched proteins were filtered against the CRAPome to remove common background contaminants (reproducibility threshold: 40%) and against a large-scale SLC interactome dataset to exclude promiscuous interactors (threshold: 80%)^79,97^. To identify proteins significantly enriched in SLC39A14 variants versus SLC39A14 wildtype, we applied the same limma-based differential analysis (log2FC > 2 and adjusted p ≤ 0.01). Gene Ontology enrichment analysis of significantly enriched proteins was performed using Enrichr^98^. Statistical analyses were conducted in R (version 4.4.1).

### Western blot and glycosylation assay

HEK293T cells expressing WT or mutant SLC39A14-Strep-HA were lysed in 50 mM HEPES pH 7.4, 250 mM NaCl, 5 mM EDTA, 1% NP-40, supplemented with 1x cOmplete protease inhibitor (Roche, #11697498001), for 15 min at 4°C. Lysates were cleared by centrifugation (10 min, 13,000 rpm, 4°C), and protein concentrations were normalized across samples based on BCA quantification. For the glycosylation assay, 25 µg of lysate was mixed with 1.5 µl GlycoBuffer 2 and 2.5 µl PNGase F (NEB, #P0704) in a total volume of 15 µl and incubated for 30 min at 37°C. Samples were then mixed with 5 µl of 4×Laemmli loading buffer containing 100 mM DTT and resolved on a 10% SDS-PAGE gel. Proteins were transferred to a nitrocellulose membrane (Amersham Protran 0.45 µm, #10600002) using a wet transfer system (Bio-Rad) for 1 hour at 110 V, followed by blocking in 5% milk in TBST for 1 hour at room temperature. Membranes were incubated overnight at 4°C with anti-HA-HRP (mouse, 1:4000; Sigma, H6355) or anti-GAPDH (mouse, 1:5000; Santa Cruz, sc-47724) in 5% milk in TBST. The following day, membranes were washed three times with TBST for 10 min each at room temperature, followed, for the GAPDH-probed membrane, by incubation with HRP-conjugated anti-mouse secondary antibody (Santa Cruz Biotech., #2064, 1:5000) for 1.5 hours at room temperature. Membranes were developed using ECL (Pierce, #32209) with ECL films (Cytiva Amersham Hyperfilm, #28906837).

## Data availability

Materials generated for this study, including cell lines and plasmids, can be obtained from the Superti–Furga laboratory following execution of a material transfer agreement. Inquiries regarding material requests can be sent to.

## Acknowledgements

We would like to acknowledge all members of the Superti-Furga lab for discussions and feedback. We thank Julio Garcia, Stefania Scorzoni and Adrijana Stefanovic for their help with lab work. Further we thank the Biomedical Sequencing Facility at CeMM for next-generation sequencing, the Next Generation Sequencing Facility at Vienna BioCenter Core Facilities (VBCF) for long-read sequencing, the Molecular Discovery Platform at CeMM for mass-spectrometric data acquisition, and the BOKU Core Facility Mass Spectrometry for performing the ionomics measurements. We also thank the Winter lab for providing reagents.

## Author contributions

A Ferdigg: conceptualization, data curation, formal analysis, validation, investigation, visualization, methodology, and writing – original draft, review, and editing.

G Onea: conceptualization, investigation, and writing – review and editing.

AK Hopp: conceptualization, investigation, and writing – review and editing.

WA Wang: conceptualization, methodology.

F Frommelt: formal analysis.

M Schoeber: formal analysis.

P Leippe: conceptualization, formal analysis, methodology. E Ferrada: formal analysis.

G Superti-Furga: conceptualization, supervision, funding acquisition, project administration, and writing – review and editing.

## AI disclosure statement

The authors used in part AI-assisted technologies to support code development and data analysis scripts and used ChatGPT (OpenAI) to check the manuscript’s spelling and syntax. The authors reviewed and edited the code and text and take full responsibility for the final content and technical accuracy of the manuscript.

---

**Supplementary Figure 1.**
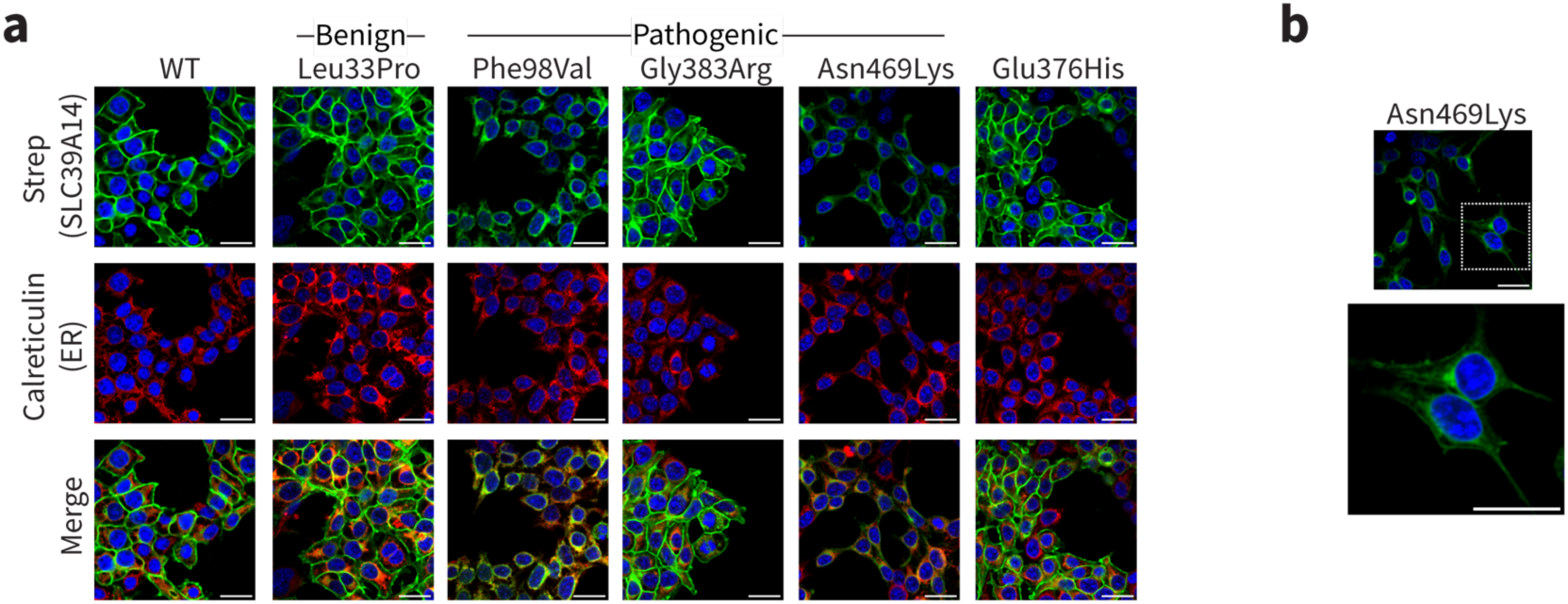
Establishing a functional profiling platform reveals distinct cellular phenotypes of pathogenic transporter variants. **a** Representative immunofluorescence images of HEK293T cells expressing wild-type (WT) or variant SLC39A14-Strep-HA (green). Calreticulin was used as the endoplasmic reticulum (ER) marker (red) and nuclei are stained with DAPI (blue). Scale bar, 25 µm. **b** Enlargement of the immunofluorescent image from Fig. 1b showing partial plasma membrane localisation of the variant Asn469Lys. Scale bar, 25 µm.

**Supplementary Figure 2.**
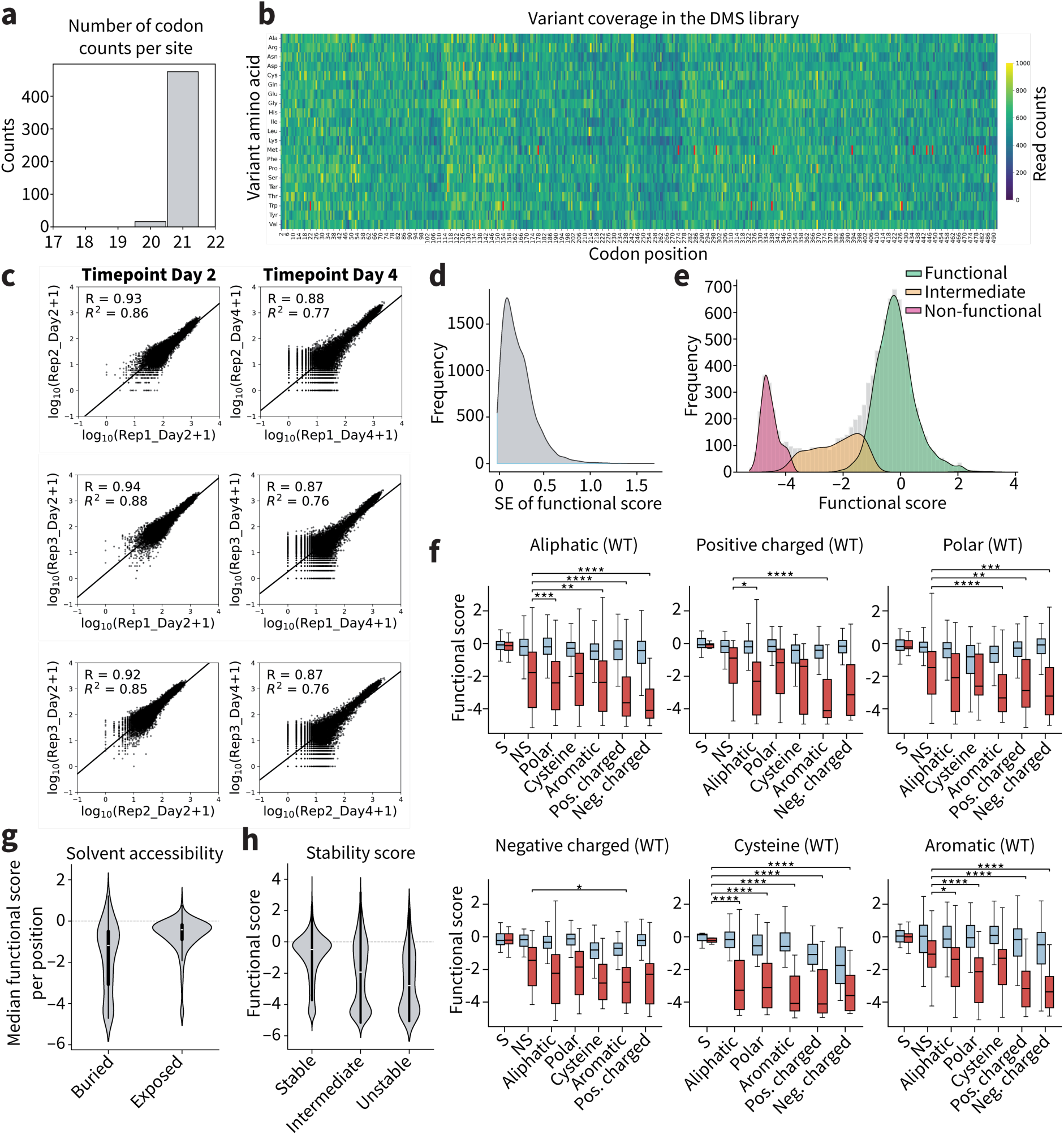
Systematic mutational profiling reveals structural and biophysical determinants of transporter function. **a** Barplot showing the number of codons per site covered in the cloned DMS library. **b** Heatmap showing the variant coverage in the cloned DMS library, missing sites are coloured in red. **c** Scatterplots comparing the log-transformed read counts per variant of three biological replicates of the DMS experiment for each of the two timepoints. Pearson correlation coefficients are written at the top left of each plot. **d** Histogram of the standard error of the DMS-derived functional scores. **e** Functional score-based categorical assignment of variants using a Gaussian Mixture Model (functional *n* = 6529, intermediate *n* = 2101, non-functional *n* = 1659). **f** Functional scores of amino acid substitutions grouped by the category of the wild residue (facets) and substituted residue (x axis). (S), synonymous amino acid substitutions; (NS), substitutions that did not alter the physicochemical property at the mutagenesis site. Variants are stratified by low (blue) and high (red) mutational sensitivity of the affected position. Box plots show the median and interquartile range; whiskers indicate 1.5×IQR. High-sensitivity variants were compared with the (NS) reference group, or with the (S) group when (NS) was unavailable. Brackets indicate significant Holm-adjusted pairwise comparisons (* *p* < 0.05; ** *p* < 0.01; *** *p* < 0.001; **** *p* < 0.0001). **g** Relationship between relative solvent accessibility and mutational tolerance in SLC39A14. Protein positions were classified as buried or exposed based on their relative solvent accessibility in the AlphaFold3-predicted homodimer structure (buried, ≤25%; exposed, >25%). Violin plots show the distribution of median functional scores across positions; embedded box plots indicate the median and interquartile range. Groups were compared using a two-sided Mann–Whitney U test (*U* = 17,999, *p* = 2.00 × 10⁻¹⁴). **h** Relationship between predicted structural stability of the mutant homodimer and variant function. Variants were classified as stable (ΔΔG < 5 kcal/mol), intermediate (ΔΔG 5–20 kcal/mol), or unstable (ΔΔG > 20 kcal/mol). Violin plots show functional score distributions for individual missense variants; embedded box plots indicate the median and interquartile range. Functional score was negatively correlated with predicted dimer stability score (two-sided Spearman correlation, *ρ* = −0.245, *n* = 7,885 variants, *p* = 7.50 × 10⁻¹⁰⁸).

**Supplementary Figure 3.**
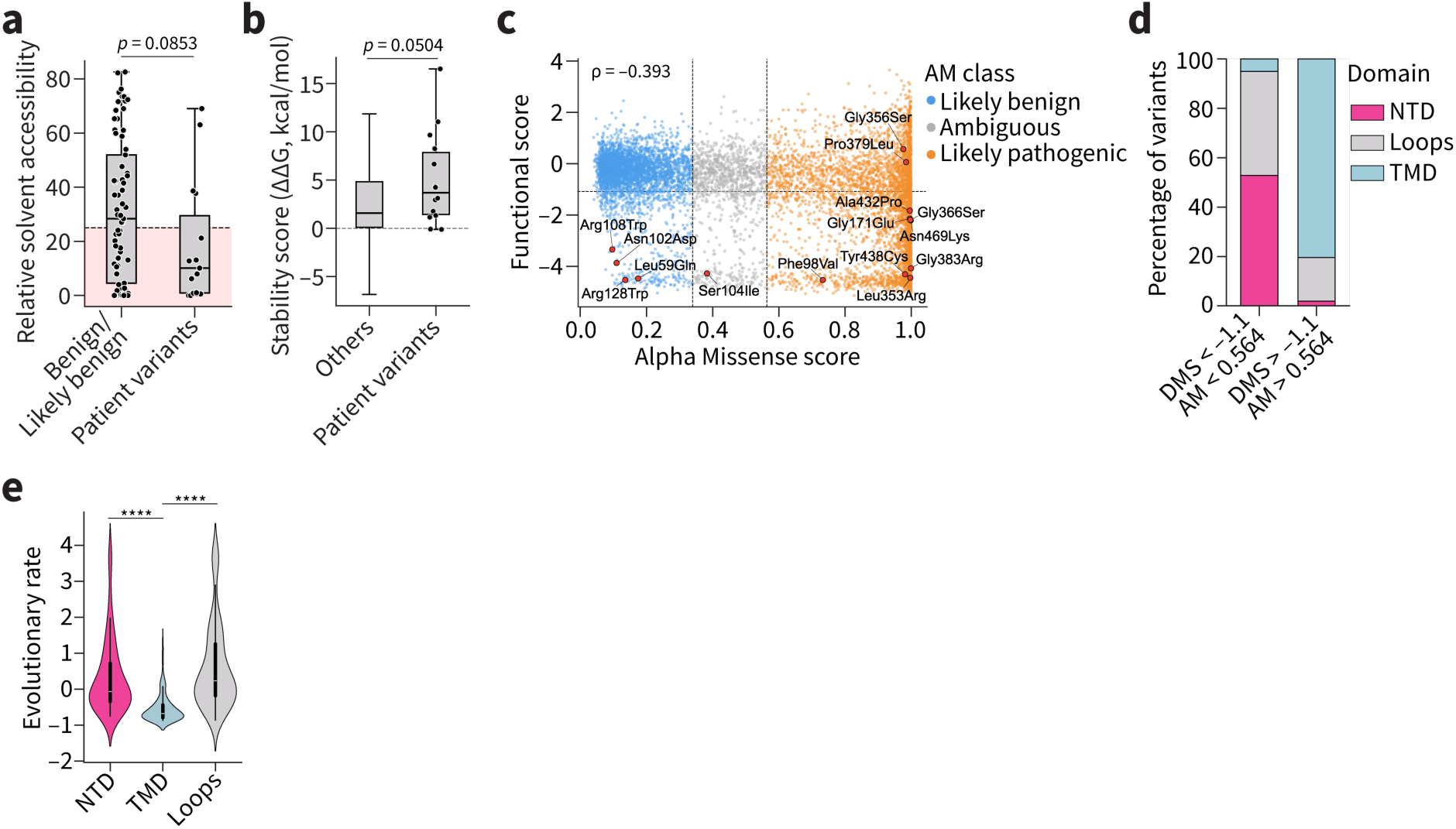
The transporter mutational landscape captures clinical pathogenicity. **a** Solvent accessibility of residues in the dimeric AF3-predicted SLC39A14 structure affected by benign/likely benign variants from ClinVar/gnomAD and reported patient variants. Box plots show the median and interquartile range, with individual protein-level variants overlaid. Stop-gain variants were excluded. The dashed line indicates the predefined accessibility threshold of 25; the shaded area denotes the buried range. Group differences were assessed using a two-sided Mann–Whitney *U* test. **b** Predicted dimeric SLC39A14 stability scores of patient variants, compared with those of all other variants in the DMS dataset. Box plots show the median and interquartile range. Individual points are shown for patient variants. The dashed horizontal line indicates a stability score of zero, with higher values indicating predicted reduced stability of SLC39A14 dimer structure. Groups were compared with two-sided Mann–Whitney U test (*n* = 14 and *n* = 7,871, *U* = 38,444, *p* = 0.0504). **c** Comparison between DMS-derived functional score and AlphaMissense (AM) score for all missense variants of SLC39A14. Variants coloured by AM class as likely benign (AM score < 0.34), ambiguous (AM > 0.34 and < 0.564) or likely pathogenic (AM score > 0.564). Variants with functional scores beyond two standard deviations of the synonymous variant distribution (horizontal dotted line) are DMS-pathogenic. Red dots indicate missense variants reported in SLC39A14 patients. Spearman correlation coefficient *ρ* = –0.393. **d** Stacked bar graph showing the distribution of the protein domains bearing the variants of the indicated region from plot (c). NTD, N-terminal domain; TMD, transmembrane domain. **e** Violin plot showing the distribution of the evolutionary rate of positions in the N-terminal domain (NTD), transmembrane domain (TMD) and loops across 155 SLC39A14 orthologs. Higher rate indicates lower conservation. Significance was determined through pairwise Mann-Whitney *U* tests with Bonferroni correction (**** *p* < 0.0001). Only significant changes are shown.

**Supplementary Figure 4.**
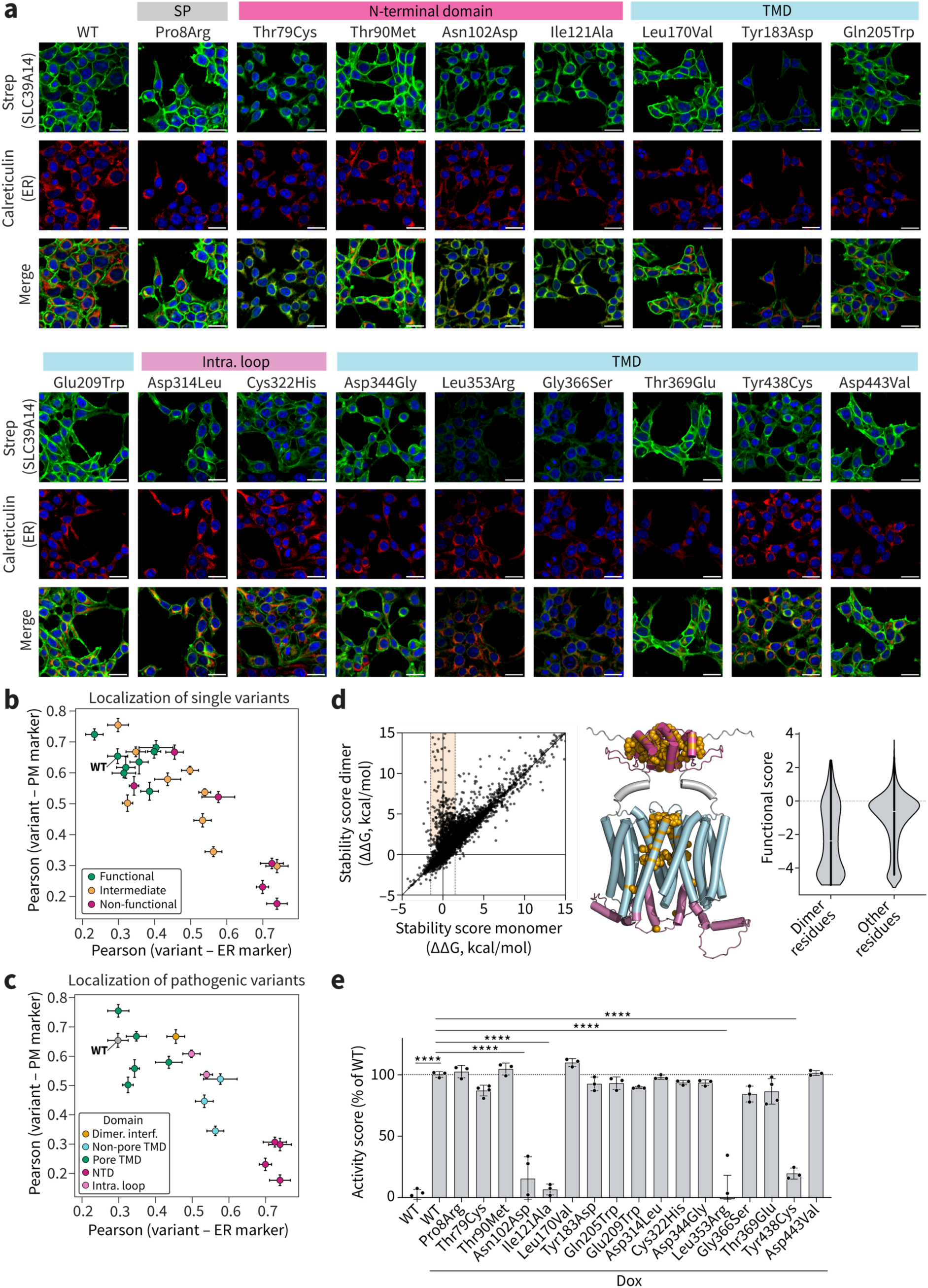
Loss-of-function variants segregate into distinct mechanistic classes. **a** Representative immunofluorescence images of HEK293T cells expressing wild-type (WT) or variant SLC39A14-Strep-HA (green). The endoplasmic reticulum (ER) is labelled with Calreticulin (red), and nuclei are stained with DAPI (blue). Secondary-structure elements are indicated above the images. TMD, transmembrane domain; SP, signal peptide. Scale bar, 25 µm. **b** Localization plot from Fig. 4b coloured by DMS-derived functional class. **c** Localization plot from Fig. 4b of variants with functional class ‘Intermediate’ or ‘Non-functional’, coloured by the protein domain of the mutation; Pore TMD are variants lining the central pore, Non-pore TMD are variants located elsewhere in the TMD; NTD, N-terminal domain; Dimer. Interf., dimerization interface; Intra. loop, intracellular loop. **d** Left panel: Comparison of predicted stability scores for SLC39A14 variants modelled as an isolated monomer (x-axis) versus within a mixed dimer (mutant + WT monomer; y-axis). Each point represents one variant; variants with SD > 1.5 were excluded (dotted lines). The shaded region highlights variants that specifically destabilize dimerization. Middle panel: Residues within the top 20^th^ percentile of dimer-destabilizing residues are mapped onto the AF3-predicted SLC39A14 homodimer structure. Right panel: The violin plot compares DMS functional scores of variants found at positions of the top 20^th^ percentile of dimer-destabilising residues versus all other positions, excluding synonymous and stop-gain variants. Boxplots show median and interquartile range; significance was assessed by Mann-Whitney test with Holm correction (*U* =1,769,902, *p* = 2.14 × 10^−42^). **e** Bar graph showing the activity scores of WT and variant SLC39A14 as percentage of WT derived from manganese dose-response viability curves. Statistical significance was determined using one-way ANOVA with Dunnett’s correction (\*\*\*\**p* < 0.0001).

**Supplementary Figure 5.**
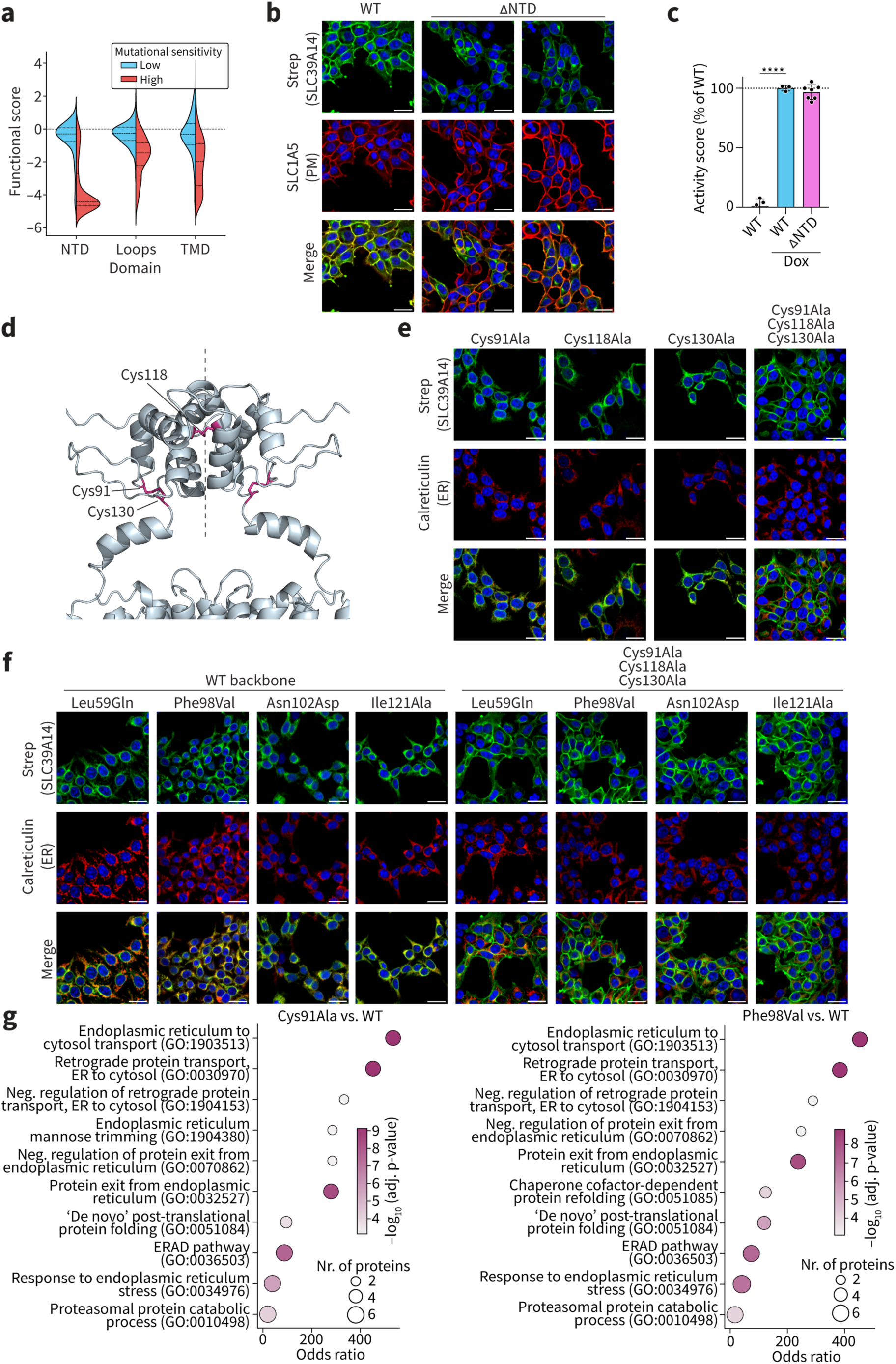
A folding checkpoint uncouples cellular transporter activity from intrinsic transport competence. **a** Split violin plot shows the distribution of the DMS-derived functional scores for missense variants in the N-terminal domain (NTD; residue 40–130), transmembrane domain (TMDs; residues 150–176, 180–211, 220–253, 330–361, 363–391, 395–422, 425–457, 461–488), and loop regions including signal peptide (Loops, all remaining residues) separated by the mutational sensitivity of the corresponding protein site. **b** Representative immunofluorescence images of HEK293T cells expressing wild-type (WT) or ΔNTD-SLC39A14 (Δ40–130) labelled in green. The plasma membrane (PM) is labelled with SLC1A5 (red), and nuclei are stained with DAPI (blue). Scale bar, 25 µm. **c** Bar graph shows the activity scores of ΔNTD-SLC39A14 as percentage of WT SLC39A14 scores, derived from manganese dose-response curves. Data show mean ± SD from at least three independent replicates. Statistical significance was determined using one-way ANOVA with Dunnett’s correction (**** *p* < 0.0001). Only significant changes are shown. **d** Structure of the N-terminal domain of the AlphaFold3-predicted SLC39A14 homodimer. Purple bonds indicate predicted disulfide bonds between Cys91–Cys130 and Cys118–Cys118. **e** Representative immunofluorescence images of HEK293T cells expressing SLC39A14-Strep-HA variants (green). The endoplasmic reticulum (ER) is labelled with calreticulin (red), and nuclei are stained with DAPI (blue). Scale bar, 25 µm. **f** Representative immunofluorescence images of HEK293T cells expressing N-terminal-domain variants of SLC39A14-Strep-HA (green), either in the wild-type backbone or in an N-terminal-domain cysteine-deficient backbone (Cys91Ala, Cys118Ala, Cys130Ala). The ER is labelled with calreticulin (red), and nuclei are stained with DAPI (blue). Scale bar, 25 µm. **g** Gene ontology (GO) biological process enrichment analysis of enriched proteins in Cys91Ala (left panel) and Phe98Val (right panel) relative to WT (log_2_FC > 2) from the interaction proteomics analysis. The top 10 most significantly enriched GO terms (adjusted p-value ≤ 0.01) are shown for each variant. Dot position indicates odds ratio, dot size indicates the number of overlapping proteins annotated to each term and dot colour indicates statistical significance (–log_10_ adjusted p-value).

**Supplementary Figure 6.**
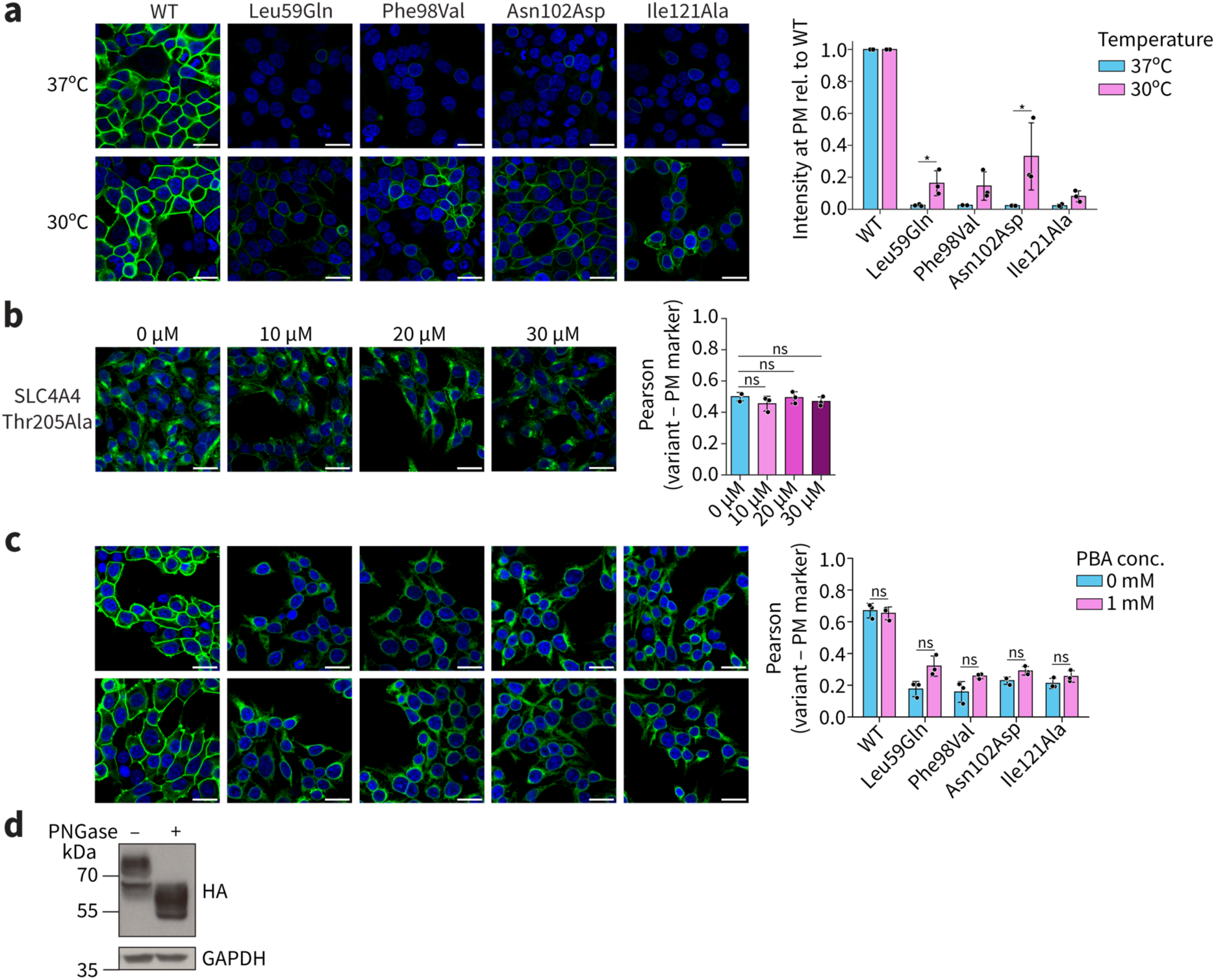
Pharmacological intervention reverses a shared trafficking defect in pathogenic variants. **a** Representative immunofluorescence images of non-permeabilized HEK293T cells expressing wild-type or N-terminal-domain variants of SLC39A14-Strep-HA (green) cultured for 24 hours at 30°C or 37°C. Nuclei are stained with DAPI (blue). Scale bar, 25 µm. Bar graph shows the intensity of the Strep signal at the segmented plasma membrane relative to WT. Statistical significance was assessed using two-sided paired - tests on log-fold change transformed values comparing 37°C and 30°C measurements within each variant, with *p*-values adjusted for multiple comparisons using the Holm method (* *p* < 0.05). **b** Representative immunofluorescence images of HEK293 JumpIn cells expressing the mislocalised SLC4A4-Strep-HA Thr205Ala variant (green) treated overnight with the indicated concentrations of the SLC39A14 inhibitor PPTD. Nuclei are stained with DAPI (blue). Scale bar, 25 µm. Bar graph shows Pearson correlation coefficient between the Strep signal and the plasma membrane marker SLC1A5 (not shown). Data are mean ± SD from three independent experiments. Statistical significance was assessed using two-sided Welch’s unpaired - tests comparing untreated and PPTD-treated groups, with *p*-values adjusted for multiple comparisons using the Holm method. **c** Representative immunofluorescence images of HEK293T cells expressing wild-type or N-terminal-domain variants of SLC39A14-Strep-HA (green) treated overnight with 1 mM 4-phenylbutyric acid (PBA). Nuclei are stained with DAPI (blue). Scale bar, 25 µm. Bar graph shows Pearson correlation coefficient between the Strep signal and the plasma membrane marker SLC1A5 (not shown). Data are mean ± SD from three independent experiments. Statistical significance was assessed using two-sided Welch’s unpaired - tests comparing untreated and PBA-treated groups for each variant, with *p*-values adjusted for multiple comparisons using the Holm method. **d** Western blot analysis of lysates from HEK293T cells expressing wild-type SLC39A14-Strep-HA treated with the glycosidase PNGase F. SLC39A14 was detected with anti-HA antibody, and GAPDH served as a loading control.

